# A single-molecule atlas of human mitochondrial RNA processing and modification across 15 tissues

**DOI:** 10.64898/2026.12.02.770478

**Authors:** Adriano Fonzino, Vincenzo Angiulli, Grazia Visci, Rosa Di Lorenzo, Francesco Bruni, Ernesto Picardi, Graziano Pesole

## Abstract

Human mitochondrial RNA processing, polyadenylation and epitranscriptomic modifications have so far been studied with separate, short-read techniques. Here we used native nanopore direct-RNA sequencing to capture all three layers simultaneously, at single-molecule resolution, across 73 post-mortem samples spanning 15 human tissues. We characterized mitochondrial transcript boundaries, maturation states, poly(A)-tail lengths, and epitranscriptomic signatures within natively sequenced molecules. Our analysis demonstrated the potential of this platform and its recently released basecalling systems to simultaneously elucidate extra-long polycistronic transcripts, heterogeneous processing intermediates, and extensive RNA modifications distributed across unprocessed mitochondrial tRNAs, rRNAs, and other biotypes. Epitranscriptomic profiles showed marked tissue-specific variation, with both conserved and tissue-enriched patterns, suggesting a coordinated relationship among RNA modifications, cleavage, and polyadenylation. Overall, our findings support nanopore direct-RNA sequencing as a robust framework for multi-omics integrated analysis of the mitochondrial RNA landscape, with strong potential for investigations in physiological and disease-associated contexts.

**Graphical Abstract:** 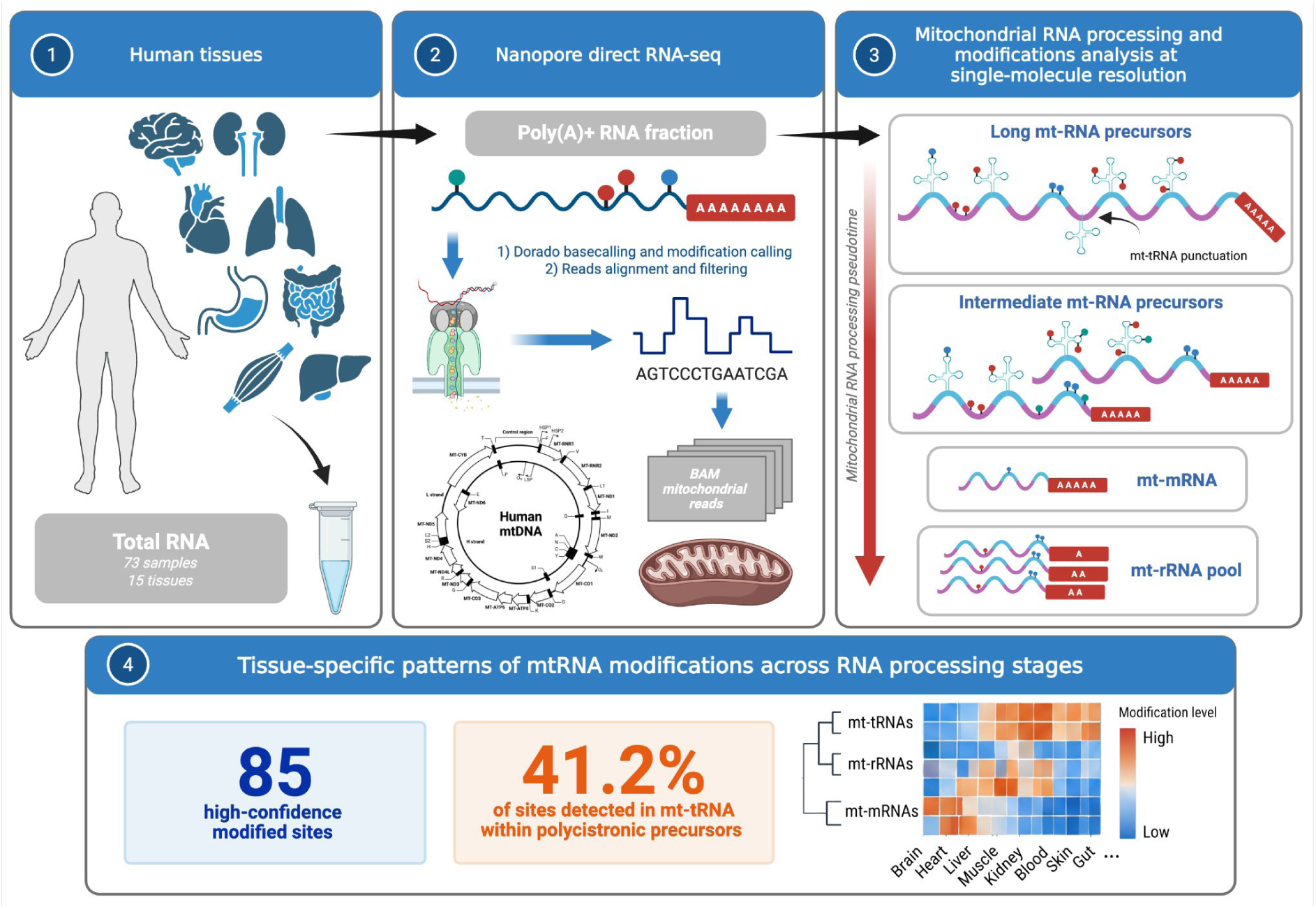

## Introduction

Mitochondria are essential organelles sustaining cellular energy metabolism, coordinating metabolic signalling, regulating cell fate and participating in several diseases such as tumours and neurological disorders, but also ageing processes, supporting the so-called Senescence-Associated Secretory Phenotype (SASP).[1–7] These organelles originated by the incorporation of ancient prokaryotic ancestors into the primordial eukaryotic cell.[1–3] This ancestor has lost the vast majority of its genes during evolution, while many have been stably integrated into the nuclear genome, providing additional layers of protection and regulation, and followed completely different patterns across the three domains of life.[8–10] The modern human mitochondrial genome is compact, consisting of a 16 kb double-stranded circular genome with a strongly asymmetrical base distribution. The Heavy-strand (H-strand) has high gene density and is enriched in guanosine (G), while the Light-strand (L-strand) is enriched in cytosine (C). To sustain their bioenergetic role, mitochondria harbour in their compact genome 37 genes encoding 13 proteins (11 messenger RNAs, mRNAs), 22 transfer-RNAs (tRNAs), and 2 ribosomal RNAs (rRNAs). Of these, 28 map on the H-strand and include 12 protein-coding genes, 2 rRNAs, and 14 tRNAs. In contrast, the L-strand encodes only a single mRNA (*MT-ND6* gene) and 8 tRNAs.[1,3,11] From a functional perspective, all these genes exploit very specialized duties contributing to the adaptive biogenesis of oxidative phosphorylation (OXPHOS) machinery. The transcription in human mitochondria is governed by specialized RNA biology, with long polycistronic transcripts being transcribed from the three canonical promoters located inside the displacement loop (D-loop).[1,12] These long precursors are then matured through a tRNA punctuation mechanism, where tRNA secondary structures are recognized and cleaved by RNase enzymes.[1,11,13] This step is then followed by polyadenylation that can serve both stabilizing and destabilizing functions.[14–16] This mechanism is not the rule; for instance, both *ATP8*/*ATP6* and *ND4L*/*ND4* pairs are protein-coding genes translated as bicistronic units.[3,17] Despite the human mitochondrial genome and transcriptome have been extensively studied, the real full repertoire of mitochondrial RNAs (mtRNA) is far from being completely elucidated.[11,18,19] Superimposed on this architecture, there is an emerging layer of epitranscriptomic regulation, chemical mtRNA modifications critical for mitochondrial ribosome biogenesis, translational fidelity, and disease pathogenesis. Some of the most important modifications are deposited on mt-tRNAs and mt-rRNAs due to nuclear-encoded writer enzymes imported into the organelle, such as PUS1, RPUSD4, MRM3 and NSUN4[1,16,20]. Several transcriptome-wide studies precisely mapped these mitochondrial mtRNA modifications such as pseudouridine (Ψ) and N1-methyladenosine (m1A).[21–24] Because of mitochondrial transcription biology, antisense-mtRNAs are also inevitably produced during antiparallel polycistronic transcript maturation and may therefore represent a target for these writer enzymes.[6,11,19,25] Yet our understanding of the mitochondrial transcriptome and epitranscriptome remains fragmentary: conventional short-read sequencing cannot simultaneously resolve full-length transcript structure, processing intermediates, and mtRNA modifications at single-molecule resolution [26–31], leaving a significant gap in decoding mitochondrial gene regulation in health and disease. The existence of epitranscriptional modifications has been widely studied using a miscellaneous set of techniques, making it challenging to have a centralized understanding of these processes.[1,21–25,32–34] In this context, Oxford Nanopore Technologies (ONT) offers new opportunities to address these gaps by enabling direct and native sequencing of DNA and RNA (dRNA). It relies on an array of nanometric-sized biological pores through which DNA/RNA filaments are forced to pass, driven by molecular motors. Fluctuations in current intensities due to filament translocation are recorded in real time and converted into nucleotide sequences via artificial intelligence-based basecalling models. Raw electric signals contain relevant hidden information related to non-canonical nucleotides.[26,35–38] These features are very promising in mitochondrial genomics. Indeed, ONT has been successfully used to discriminate high-confidence mitochondrial DNA (mtDNA) from Nuclear Mitochondrial sequences (NUMTs), leveraging methylation levels.[28] Obviously, ONT features might therefore be harnessed to investigate mtDNA gene-expression as well, providing a detailed analysis of full-length transcripts and their maturation intermediates, and to unveil the repertoire of ribonucleotide modifications. Despite growing interest in long-reads and epitranscriptomics, and substantial evidence for the critical role of mtRNA modifications in accurate protein synthesis and mitochondrial diseases, the application of ONT to the mitochondrial human transcriptome remains largely unexplored or limited to specific cases.

To address these limitations in understanding mtRNA processing and epitranscriptomic regulation across human tissues, we comprehensively analysed dRNA nanopore sequencing data from 73 GTEx[39] samples spanning 15 tissue types. Using a dedicated bioinformatic pipeline, we produced a first integrated, single-molecule resolved image of the mitochondrial transcriptome by simultaneously characterizing transcript boundaries, RNA maturation states, epitranscriptomic modifications, and poly(A)-tail lengths. This approach allowed us to assess the complexity of mtRNA processing, including the presence of epitranscriptomic modifications in long polycistronic transcripts and their maturation intermediates, while also evaluating the potential to expand the repertoire of detectable RNA modifications. By comparing multiple tissues, we found that the identified molecular features can be either conserved or tissue-specific, and we then assessed their potential relationship with transcript cleavage and polyadenylation mechanisms. Collectively, this study makes four main contributions to the field. First, it provides the first single-molecule, tissue-resolved atlas of the human mitochondrial epitranscriptome, spanning 73 post-mortem samples across 15 GTEx tissues. Second, it evaluates whether the detection of mtRNA modifications can be extended to m1A by leveraging basecalling-derived features. Third, it shows that epitranscriptomic modifications are deposited co-transcriptionally on long polycistronic precursors, ahead of RNA processing and polyadenylation. Finally, together with the curated catalogue of 85 high-confidence modified sites (Table S1), we generated a nanopore dataset that we expect will constitute a valuable resource for the field, supporting future studies of mtRNA processing, epitranscriptomics, and their roles in disease.

## Results

### GTEx Dataset Description and Sequencing General Overview

ONT is emerging as an innovative third-generation sequencing platform thanks to its unique PCR-free protocols. Its accuracy has improved through advances in pore chemistry and the evolution of dedicated basecalling systems. This technology has been widely evaluated in transcriptomics across different species and can also be harnessed to capture organellar transcripts. Despite that, a complete assessment of the potential of the new RNA004 pore across different human tissues is still lacking. We filled this gap by analysing ONT dRNA sequencing data from 73 GTEx[39] samples spanning 15 human post-mortem tissues from individuals with age of 51 ± 13.37 years (Mean ± St.Dev., N=73 samples; Fig. S1A-B). We sequenced a total of 1.083e+09 reads, with 70.24 ± 7.18% passing quality control procedures and with an N50 of 1437.31 ± 262.44 bases (Mean ± St.Dev.; N=73). A total of 6.941e+08 reads were successfully mapped primarily against the hg38 reference genome (91.45% of all passed reads, on average). Of these, about 29% mapped to the mitochondrial genome, with a minimum percentage of ∼7.5% for an Artery - Tibial (∼580 thousand reads) sample and a maximum of 57.78% for a Brain - Spinal Cord (∼4.78 million reads). As expected, ONT dRNA sequencing retrieved and mapped millions of high-quality mitochondrial reads, clearly revealing the large variability across tissues (Fig. 1A and Table S2). Of note, because native ONT RNA sequencing (SQK-RNA004) relies on ligation to an intact 3′ poly(A) tail, our primary dataset predominantly captures the polyadenylated fraction of the mitochondrial transcriptome; non- or poorly-adenylated RNA species, including mature mt-tRNAs and part of the mt-rRNA population, are expected to be underrepresented unless they carry endogenous oligo/poly(A) extensions, a limitation we specifically addressed through an additional in-vitro polyadenylation experiment (see below and Fig. 5E-F). According to previously reported results on human cell-lines obtained using the first RNA001 sequencing kit[31], global apparent gene expression predominantly originated from the H-strand, with only about 2-3% of all the mitochondrial reads aligned along L-strand (Fig 1A). For the H-strand, a substantial portion of the sequence was highly covered and, to a lesser extent, also at the tRNA punctuation sites, while the most expressed gene was *MT-RNR2*, encoding 16S ribosomal RNA. Poly(A)+ transcripts mapped instead more rarely on L-strand, where a high single peak was detectable close to the LSP region, which could be accounted for by 7S RNA (Fig.1B and Fig.S2A-H, Fig.S3A-G). Although the RNA004 pore improved both read identity and throughput, we still observed a 5’-end bias; several strategies could be used (when needed) to select longer reads, sacrificing some data.[40]

**Figure 1.**
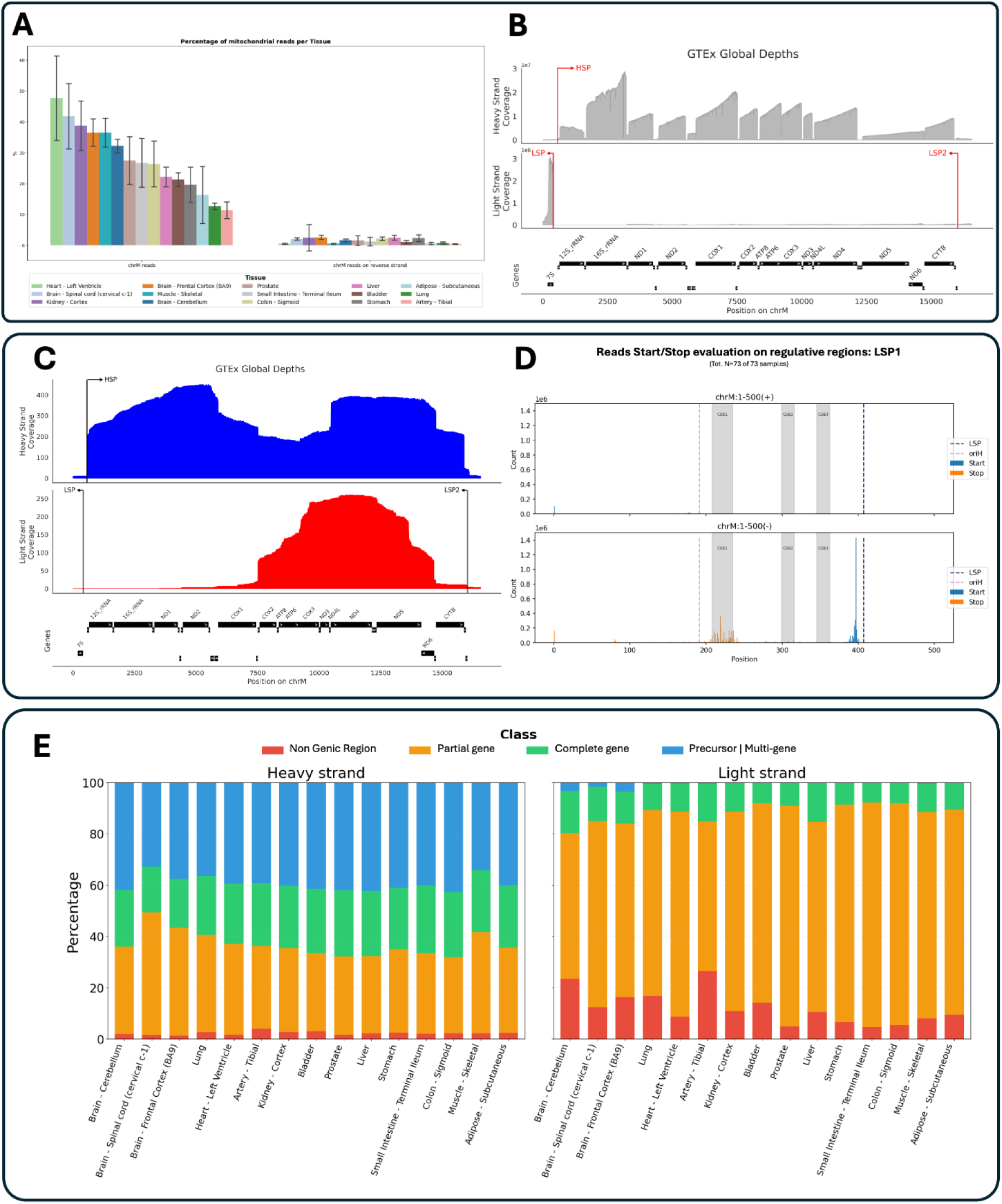
ONT long-reads can be exploited for the multi-omics characterization of mitochondrial transcriptomes. **(A)** Tissue-specific percentage of primary-mapped mitochondrial reads relative to total primary aligned reads (left) and percentage of reverse-strand mapped reads (right) on total mitochondrial reads. **(B)** Visualization of summed depths of coverage across the whole mitochondrial genome computed in all the 73 sequenced GTEx samples. On the bottom, genomic GENCODE V49 annotation tracks with the additional 7S RNA feature (HSP: Heavy Strand Promoter; LSP: Light Strand Promoter; LSP2: Light Strand Promoter 2). **(C)** The same coverage profiles of mitochondrial reads with a read-length >= 5 kb used as a proxy for progenitor polycistronic RNAs (B-C, 12S_rRNA and 16S_rRNA stands for *MT-RNR1* and *MT-RNR2* genes products, respectively). **(D)** Evaluation of the start-stop coordinates for all reads crossing the 7S RNA locus: as expected, poly(A)+ reads are specifically expressed on the L-strand, with alignments starting with a relevant peak close to LSP (blue bars) coordinate and stopping, with a larger variability, within the CSB1 interval (orange bars). **(E)** Classification of reads in different classes based on the number and the percentage of annotated covered loci/genomic features.

### Direct-RNA sequencing provides a new level of detail at a single-molecule resolution for long mitochondrial RNA cleavage intermediates

Given our dataset heterogeneity and the long native reads provided by the ONT dRNA protocol, we examined the longest reads, which could represent intermediate precursors of polycistronic mtRNAs. We recovered a small subset of very long reads (∼1000 reads ≥ 5kb) spanning large portions of the mitochondrial genome on both strands. H-strand reads formed two broad coverage domains. The first extended from the HSP and showed stepwise decreases corresponding to the 5′ boundary of MT-CO1, near the W-A-N-C-Y region, and to its 3′ end. A second abrupt increase occurred at the 5′ end of *MT-ND4L*, followed by two stepwise decreases at the 5′ and 3′ boundaries of *MT-CYB* (Fig. 1C, upper blue panel). L-strand reads instead formed a single broad high-coverage domain, roughly extending from the LSP to again the W-A-N-C-Y mt-tRNA cluster (*MT-TW*, *MT-TA*, *MT-TN*, *MT-TC*, and *MT-TY*). Following L-strand transcription, the coverage profile showed stepwise increases at the *MT-ND6*/*MT-TE* junction and within *MT-ND5*, followed by decreases around the *MT-ATP6*/*MT-CO3* and *MT-TS1*/*MT-TD* junctions (Fig. 1C, lower red panel). Because dRNA sequencing selectively captures poly(A)+ molecules, this pattern suggests that ONT can recover low-abundance, very long mtRNA species that have entered the 3′-end maturation pathway. Notably, the L-strand is extensively covered. Although this strand contains sparse canonical genes, it is pervasively transcribed and gives rise to numerous antisense-mtRNAs that are normally subjected to rapid turnover. These reads potentially represent transcripts that escape, precede, or are incompletely processed by the SUV3/PNPase-dependent surveillance machinery[41].

We subsequently better assessed the ONT ability to accurately define transcript boundaries, a prerequisite for characterizing the complex and heterogeneous landscape of mtRNA maturation across tissues. To this end, we focused on the L-strand-derived 7S RNA, performing a detailed analysis of read start-stop coordinates within chrM:0-500 (Fig. 1D). The 7S RNA is an abundant polyadenylated mitochondrial long-non-coding RNA (mt-lncRNAs) whose 5’ end originates at the L-strand promoter (LSP) while its 3’ ends terminate heterogeneously within the Conserved Sequence Box 1 (CSB1)[11]. All these peculiarities make this transcript a useful and challenging endogenous benchmark for evaluating transcript-boundary detection in mitochondria. Because ONT dRNA sequencing proceeds from the 3’ toward the 5’ end, the 3’ extremity is expected to be comparatively well preserved; conversely, the distal 5’ end should be more affected by the characteristic terminal loss, due to both semi-random incomplete translocation and the known final molecular motor detachment. Consistently, the vast majority of 7S RNA 5′ boundaries clustered close to the annotated LSP at chrM:407(-), predominantly within the chrM:395-400(-) interval, in agreement with the approximately 10-15 nt 5’ end loss. More importantly, the 3’ ends clustered within the CSB1 region while displaying greater positional heterogeneity than the 5’ boundaries, recapitulating the previously reported biological variability of 7S RNA termination within CSB1[42]. Thus, the intrinsic biological heterogeneity of 7S RNA termination on CSB1 was supported by a stronger signal/variability than on the LSP side, providing a proxy to estimate the technology’s 5’ end uncertainty. Together, these observations provided important suggestions to set thresholds applied during subsequent transcriptome-wide analysis of mitochondria maturation-states (see Materials and Methods). Using these criteria, we performed a first annotation-based classification of mtRNA molecules according to their putative maturation-state across tissues, based on the extent and the number of overlapping known mitochondrial genes (Fig. 1E). This preliminary analysis revealed a conserved, strand-specific pattern across tissues, with H-strand reads comprising substantial fractions of “complete-gene” and “precursor/multi-gene” molecules, whereas L-strand reads were predominantly classified as “partial-gene” and “non-genic” species. Notably, a considerable fraction (∼48%) of H-strand reads assigned to the “precursor/multi-gene” class corresponded to canonical bicistronic transcripts spanning either *MT-ND4L*/*MT-ND4* or *MT-ATP8*/*MT-ATP6*, indicating, as expected, that this category does not exclusively represent immature precursors. On the L-strand, most “partial-gene” reads corresponded to 7S RNA molecules, whose heterogeneous 3′ termini within the CSB1 region resulted in variable overlap with the reference annotation, as also observed in Fig. 1D. Of note, in the L-strand, a wider portion of the captured poly(A)-tailed reads was classified as “Non-genic”. Overall, this exploratory classification provided a first overview of the mtRNA processing landscape but could not fully capture the complexity of individual maturation states, and therefore served as the starting point for the more detailed analyses described in the next paragraphs.

### Evaluation of poly(A)-tail estimation algorithm in human mitochondrial RNAs reads

In human mitochondria poly-adenylation can play opposing roles when compared to the nucleus, depending on the transcript type. Most mt-mRNAs are polyadenylated by mtPAP with shorter tails (40-50 As) than those usually observed in nuclear transcripts (∼200 As). Oligo(A) tails (few As) are usually interpreted as degradation signals by the mitochondrial degradosome. These can be found in aberrant mt-mRNA due to balanced co-action of mtPAP and PDE12.[14,15,41,43] We used the ONT Dorado poly(A)-tail estimation algorithm to retrieve, for every classified read, the tail-length along with other features. Overall, in our dataset poly(A)-tails of H-strand transcripts were significantly longer than those derived from the L-strand, being 35.59 ± 20.70 (N=1.96e+08) and 23.25 ± 19.43 (N=7.90e+05) nt-long, respectively. These values were consistent with enrichment in coding transcripts of the H-strand, while reverse reads may represent transcripts of antisense-mtRNAs or 7S RNAs, the latter with a detected tail length of 27.54 ± 16.94 nt (N=4.01e+05). Importantly, poly(A)-tail length showed no significant linear correlation with read length (r = 0.015). Examining the joint distribution of poly(A)-tail and read lengths across all tissues (Fig. 2A), we found several dense clusters at characteristic lengths reflecting the size distribution of annotated mtRNAs. Across the major clusters, poly(A)-tails were predominantly centred around ∼45–50 nt, consistent with previous estimates for mature mt-mRNAs.[43,44] Notably, all tissues and clusters displayed a continuous smear toward shorter tail lengths, which could be in part accountable for aberrant oligo-adenylated transcripts.[41] This phenomenon is more pronounced in a big cluster having read lengths of 1.5-2.0 kb, mainly composed of *MT-RNR2* products and their intermediates. Polyadenylation of mt-rRNAs in humans is less understood, but these should have shorter tails, with the 12S (*MT-RNR1*) rRNA being oligo-adenylated[43] and 16S (*MT-RNR2*) rRNAs having an expected tail length of ∼20 nt[45]. This could potentially explain the effect in the above-mentioned cluster in Fig. 2A, but also justify the general discrepancy detected between apparent gene-expression of mt-rRNAs (Fig.1B). Indeed, it is noteworthy considering that ONT dRNA selects only polyadenylated transcripts, so 12S molecules can be putatively more challenging to capture. We experimentally confirmed this since poly(A)-tails of mt-rRNAs were remarkably shorter than all other non-ribosomal H-strand reads, a reproducible behaviour across all the analysed tissues (Fig. 2B). Corroborating the idea that the oligo-adenylated fraction of mtRNAs can represent a challenge for poly(A) tail capturing, there is the *MT-ND5* that is known for having shorter poly(A)-tails.[44] As expected, its mtRNA products have an average coverage comparable to the 12S (Fig. 1B).

**Figure 2.**
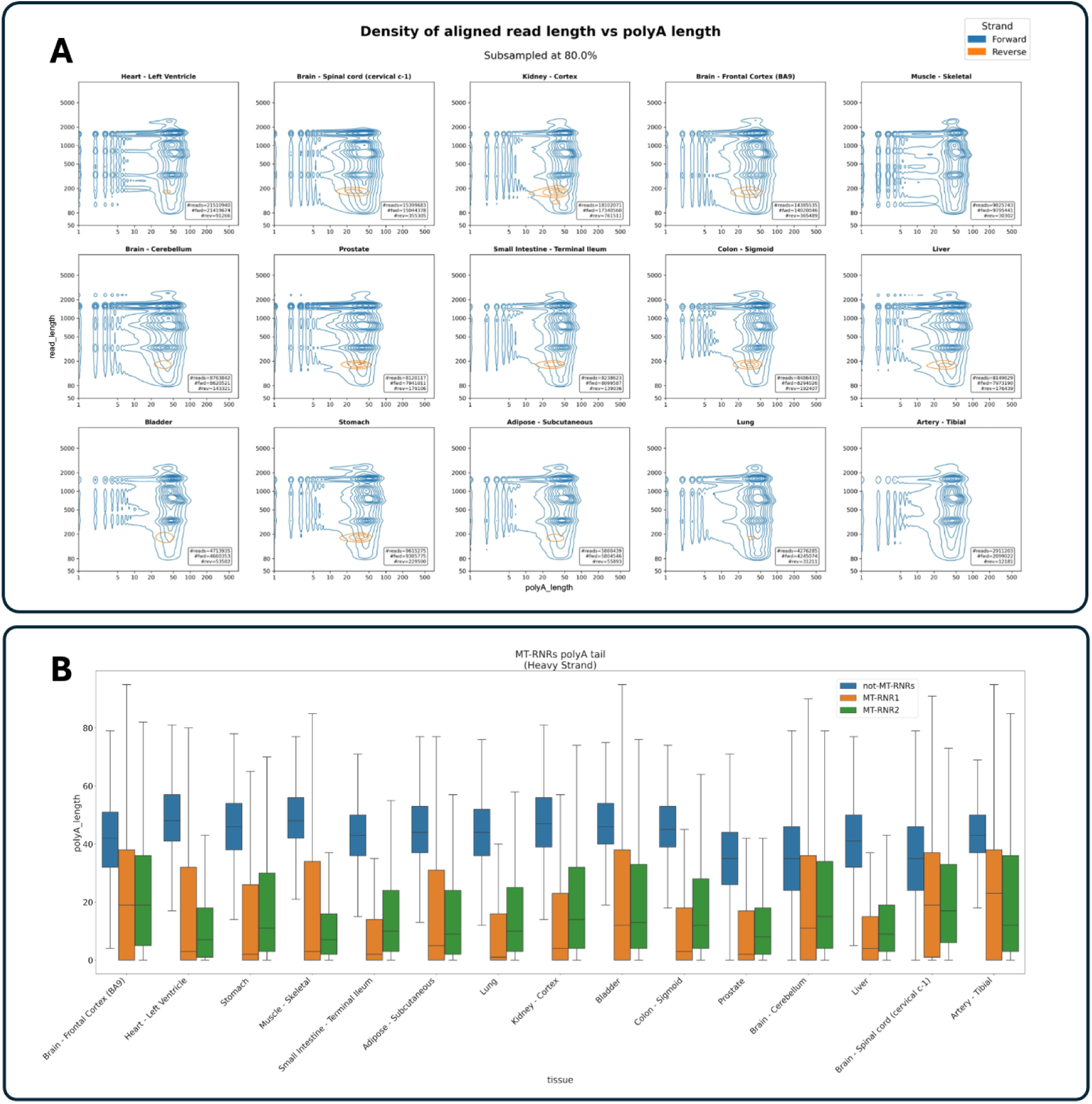
Poly(A) tail of mtRNAs can be accurately estimated across human tissues using Dorado additional functionalities. **(A)** Density plots showing the relationship between read and poly(A)-tail lengths in ONT dRNA runs. These plots were performed on all the 73 GTEx samples with a downsampling to 80%. On the y and x axis are represented the reads and the detected poly(A)-tails lengths, respectively. Density plots were divided per tissue and, internally, per strand (blue lines: H-strand reads; orange lines: L-strand reads, total and per-strand reads numerosity for each tissue are indicated within legends). **(B)** Distributions of the estimated poly(A)-tail length of transcripts deriving from Heavy-strand ribosomal (*MT-RNR1*: 12S mt-rRNA and *MT-RNR2*: 16S mt-rRNA in orange and green, respectively) and non-ribosomal (not MT-RNRs in blue) reads across 15 human tissues. The distributions are here depicted as box-plots showing the median and interquartile range (IQR), with whiskers extending to values up-to 1.5 × IQR.

### Native long-reads sequencing detects epitranscriptomic modifications on mitochondrial tRNAs embedded into partially cleaved polycistronic transcripts

The application of a very stringent filtering on modification calling probabilities and thresholds was an obligatory decision we optimized on independent in-vitro transcribed (IVT) human cell-lines (data not shown). Using our thresholds (see Material and Methods), we managed to reduce the false-positive discovery rate, minimizing technical basal noise and artifacts (Fig.3A, Fig.S4A-B) while maintaining high confidence calls throughout the highly modified mitochondrial transcriptome. At the same time, we removed all modification calls from IVT reads, corroborating our choices. Thus, we eventually identified a total of 85 high-confidence modified genomic coordinates (Table S1; Fig. 3A-D). Very interestingly, mature mt-tRNAs are not conventionally polyadenylated targets of canonical dRNA sequencing, but just by visually inspecting a single sample it was immediately clear that many modifications fell within intervals of this specific biotype. For instance, at both *MT-TL1* and *MT-TM* loci, several Ψ and m5C sites were noticeable on reads spanning far beyond the annotated tRNA interval, covering also adjacent mitochondrial regions (Fig. 3B; Fig. S4C). This clearly means that all these calls derived from partially processed polycistronic transcripts, consistent with the tRNA-punctuation model and supporting the idea that writer enzymes can target mtRNA precursors very early during maturation.

**Figure 3.**
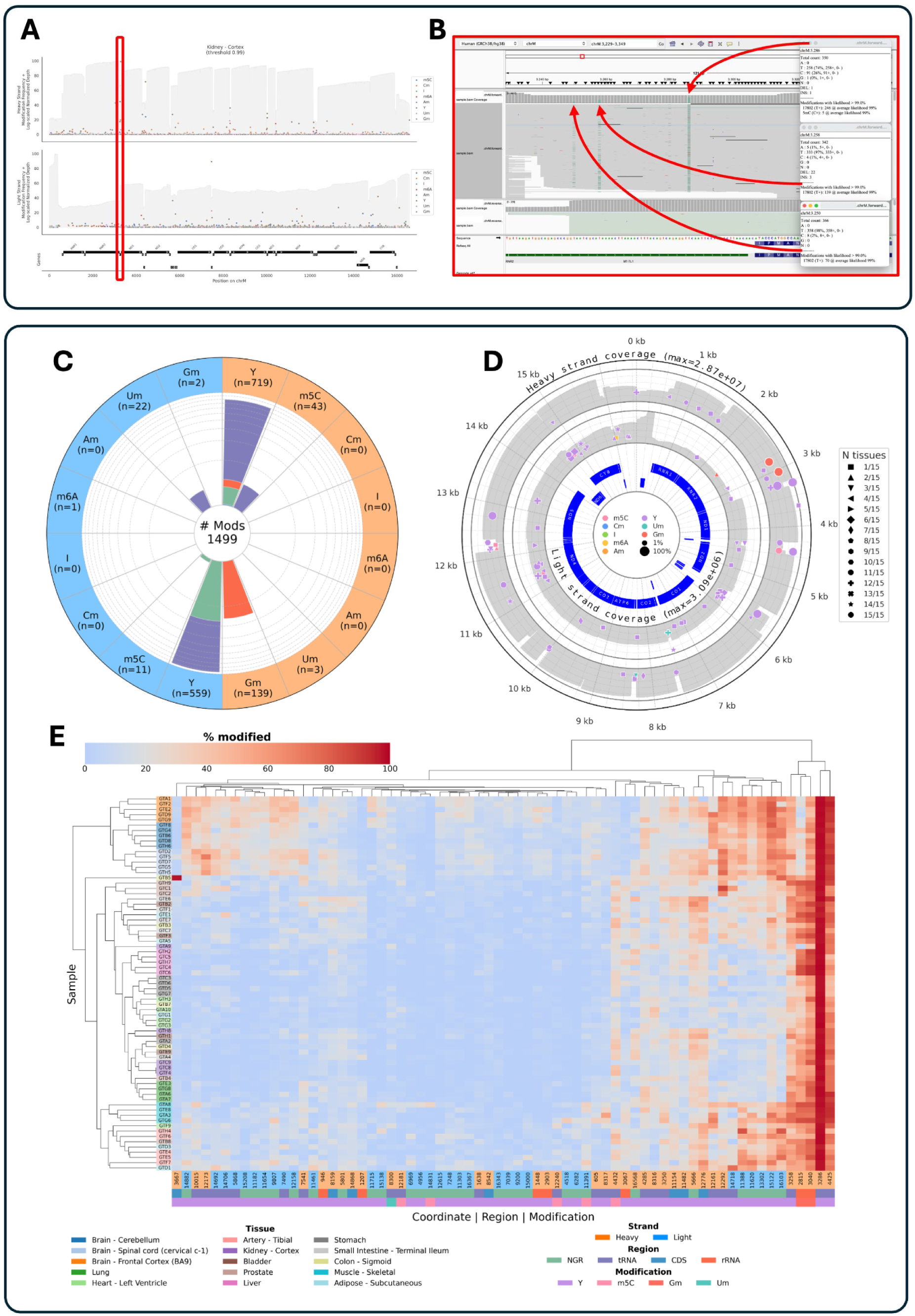
ONT long-reads can be exploited for characterizing mitochondrial epitranscriptomes at a single molecule resolution highlighting tissue specificity patterns. [Modification codes (Symbol → Name): m5C → 5-Methylcytosine; m6A → N(6)-Methyladenosine; I → Inosine; Y (Ψ) → Pseudouridine; Am → 2’-O-methyladenosine; Gm → 2’-O-methylguanosine; Cm → 2’-O-methylcytidine; Um → 2’-O-methyluridine]. **(A)** Mitochondrial RNA modification profile for a representative kidney cortex sample. Modification frequencies are shown across the mitochondrial genome separately for the heavy (top) and light (bottom) strands, together with the corresponding log-scaled, normalized (from 0 to 100 to maintain the same scale of the modification frequency) sequencing depth (depicted as background gray areas). At the base of the figure are represented most of the known gene-annotations as black-boxes with white arrows indicating the strand-orientation and the stop boundaries. Candidate modified positions are color-coded according to modification type and were identified and quantified using a stringent modification threshold of 0.99 during modkit filtering. The red box roughly highlights the genomic region displayed in panel B. **(B)** IGV view of this highlighted mitochondrial region (chrM:3229-3349 on ∼10% subset of mitochondrial reads), showing strand-specific read alignments and where representative modification sites are indicated by red arrows; the corresponding IGV pop-up windows report nucleotide counts along with base-modification calls with a likelihood >99%, illustrating a per-read level evidence of strong pseudouridylation on mt-tRNA region (*MT-TL1*) in partially-cleaved transcripts (17802 code stands for Pseudouridine). **(C)** Counts per strand of modification types across all GTEx samples, with indication of the genomic regions involved. Bar height indicates intra-strand site abundance (in percentage) on a logarithmic scale (see legend on the bottom for color code). **(D)** The same sites detected in the whole dataset but aggregated at a per-site level and depicted across entire mitochondrial circular genome along with their estimated average frequency in modified samples: background grey tracks represent log-scaled (+1) and normalized (0-100) stranded-sum of sequencing depths. Marker’s dimension and shape indicate the fraction of samples (up to 73) and tissues involved, respectively (see legends). **(E)** Hierarchical clustering of samples based on modification frequencies of selected modified sites broadly recapitulates sample body-site origin and shows tissue-specific patterns (NGR: Non-Genic-Region, see Material and Methods section).

Globally, the most abundant detected RNA modification was Ψ which dominated across the 73 GTEx samples while 35 of all the 85 high-confidence positions (41.2%) fell within mt-tRNAs tracks (Table S1; Fig. 3C-D; Fig. S4B-C).[1,46] Going into detail, abundant pseudouridylation signals were detected on *MT-TL1*, where both chrM:3258(+) (Ψ27) and chrM:3286(+) (Ψ55) were detected in all the 15 tissues, with an average frequency of ∼49% and ∼98%, respectively. Other conserved sites included chrM:4425(+) (Ψ27) of *MT-TM* and chrM:7464(-) (Ψ55) of *MT-TS1,* both involved in more at least 14 tissues, both positions consistent with previous studies performed using orthogonal techniques.[22,46] Of note, at chrM:4432(+) corresponding to the well known 5-Formylcytidine (f⁵C) 34 position, we detected ∼31% of 5-methylcytosine (m5C) in 11 tissues. Notwithstanding, possible technical artifact cannot be excluded, but an intriguing biological interpretation would be that we are observing a steady-state of the sequential pathway starting with NSUN3 depositing m5C34 that, in its mature form, is then oxidized by ALKBH1 to f^5^C34.[1,47] However, this biological point of view did not apply to all other identified sites. This is the case of chrM:7465(-) where ∼32% of 2’-O-methyluridine (Um) was reported across 12 tissues, in place of the expected m^5^U54 generated by TRMT2B at this position.[1,48] A similar interpretation can be made for the m6A weak call detected on *MT-TP,* which instead should be detected as an m1A although this miscall was observed only in a single biological replicate.

### Epitranscriptomic modifications are detectable in poly(A)+ mt-rRNAs by dRNA sequencing

Beyond low-coverage mt-tRNA sites (Fig. 1B, Fig. 3B-D), our dRNA dataset recapitulated several modifications in mt-rRNAs, as recently confirmed by another research group using similar approaches.[49] Seven high-confidence sites mapped directly within *MT-RNR1* and *MT-RNR2* genes, 5 of these confirmed by earlier studies. Previously reported Ψ299 and Ψ560 sites in the 12S rRNA were successfully recovered along with an additional candidate Ψ801. Regarding the 16S rRNA, the two known 2′-O-methylguanosines (Gm), Gm1145 and Gm1370 were heavily detected in all the tissues at frequencies of ∼56% and ∼69%, respectively. Writer enzymes responsible for these Gm modifications are MRM1 and MRM3, acting within crucial mitoribosomal functional regions.[1] Another important verified site generated by RPUSD4 is the 16S Ψ1397 at chrM:3067(+), which is of pivotal importance for large subunit stability and assembly. We detected this site with an estimated stoichiometry of about 26% across 9 tissues. For the sake of clarity, the classical dRNA sequencing is not the most suited protocol to study mitoribosomal transcripts, being usually largely deprived of poly(A)-tails in advanced maturation states.[43,50] In any case, these results suggested an early involvement of non-canonical ribonucleotides in a subpopulation of partially-matured mt-rRNAs.

### Family of antisense and non-genic mt-RNAs are heavily decorated by non-canonical ribonucleotides

A further unexpected finding in our dataset is the emergence of antisense mt-RNAs as pseudouridylation targets. Of the 85 sites, 32 mapped to antisense annotated protein-coding, mt-rRNA, or mt-tRNA regions (Table S1, Fig. 3D-E). Again, Ψ is the most abundant modification, with 29 candidates, but we also detected two plausible m5C and one Gm site. Five of these antisense Ψ candidates are strikingly conserved in more than 10 tissues, with a modification frequency above ∼34% despite the stringency of our filtering. At chrM:5666(+) corresponding to the *MT-TN* gene, Ψ was detected in all 15 tissues, while antisense Ψ signals within the *MT-CYB*, *MT-ND4* and *MT-ND5* genes were detected in more than 10 tissues. Four additional Ψ candidates localized within the control region (D-loop), among these chrM:16103(-) and chrM:16568(+) sites were strongly detectable in 14 and 12 tissues, respectively. Considering that antisense mtRNAs mainly derive from L-strand and that these should normally be subjected to a rapid turnover by the mitochondrial surveillance machinery, the reproducibility of these sites suggested that at least a subset of transcripts is sufficiently stable to become epitranscriptomically modified. However, their reliability and functional implication still need to be further elucidated using orthogonal approaches.

### Mitochondrial epitranscriptomic states detected with native RNA sequencing revealed strong tissue-specificity

As stated above, our dRNA-based de novo discovery approach, leveraging stringent filtering, led us to identify a set of 85 sites with higher reliability, called in at least a single sample/tissue. We then used these sites as a starting point to perform a grid search across all GTEx samples to quantify their stoichiometry where covered. To verify tissue specificity and confirm biological significance, we aggregated frequencies across all samples, revealing substantial quantitative heterogeneity between tissues (Fig. 3D-E; see Materials and Methods). Indeed, the hierarchical clustering based on these selected modification frequencies broadly recapitulated the tissue of origin, with many variable sites and few others appeared substantially highly and stably modified across all tissues (Fig. 3E). Altogether, these findings demonstrated the coexistence of a set of core mitochondrial epitranscriptomic modifications and a parallel variable tissue-associated set. To note, the most impacted tissue by epitranscriptomic changes is the brain, with all three analysed body-sites moving in a single big cluster separated from the one formed by all other tissues, which were, in turn, apparently less involved, such as the stomach and bladder (Fig. 3E, Fig. S5A-O and Fig. S6A-O). The big brain-related group showed a high intra-cluster concordance with the respective body-site where cerebellum, spinal-cord and frontal cortex biological replicates stratified into 3 sharp subgroups, based only on variations in mtRNA modification levels and their tissue/sample counts. In spite of the comparable number of mitochondrial mapped reads, the frontal cortex is the most modified body-site among the nervous system. On the average, native long-read sequencing uniquely preserves both transcript architecture and the modification landscape on mtRNA molecules, enabling concomitant study of mitochondrial RNA processing, maturation, and the additional epitranscriptomic layer within a single technological framework.

### The repertoire of detectable mitochondrial epitranscriptomic modifications can be potentially expanded: the m1A case

Although current ONT basecalling classifiers can “only” detect up-to-eight different RNA modifications, several alternative methods can be exploited to detect supernumerary modifications, such as m1A, in dRNA reads. This task can be carried out because ONT signals contain a huge amount of hidden information, regardless of the availability of modification-specific detection models. Thus, using a reference-guided analysis of basecalling features[26,27,36,49,51] as proxy for methylation deposition, we were able to confirm and precisely quantify two previously reported m1A sites, which have been deeply investigated over the recent years. The first one is m1A947, a well-known modification occurring in mitochondrial 16S rRNA corresponding to the genomic coordinate chrM:2617(+).[1] Using deterioration in basecalling quality scores as a surrogate for m1A presence, we detected strong, strand-specific perturbations around this site. Its deposition appeared to be consistent across all GTEx tissues and samples, but with variable tissue-specific levels and roughly involving the entire surrounding chrM:2610-2619(+) region (Fig. 4A-D). Because of that, this tissue-related redundancy across a short interval well-supported the evidence that the observed alterations in basecalling features are more likely due to a biological effect rather than a sudden technical issue. Furthermore, using mismatched bases as a predictor for m1A level, we estimated its stoichiometry to values close to 60% (Fig. S7A-G).[23,24] To note, another factor confirming our finding is the robust decrease in quality scores of C-G-T mismatched bases at chrM:2617(+) with respect to the expected aligned As (Fig.4A,E). In any case, modern ONT dRNA basecalling models became very accurate since mitochondrial homoplasmic variants can be accurately detected as one case localized in the m1A947 downstream region of a GTEx sample (Fig. 4A). Epitrascriptomic depositions are indeed co- post-transcriptional events which should specifically affect the information encoded by only one filament of the double-strand, while genomic variations are likely supported by changes on both strands, making it possible to robustly discriminate between these alternative sources of variability in mitochondrial transcriptomes. Remarkably, medium-range (∼5 nt) perturbations due to m1A947 were also confirmed in native reads of independent human cell lines, while, as the opposite, these were completely obliterated in matched-IVT alignment profiles, here used as negative controls (Fig. S7E-H). In IVT reads, this disturbance was fully replaced by high-quality G-T substitution focused, at a similar mismatch-rate, on chrM:2617 position. These substitutions are known to occur during cDNA conversion step due to either reverse transcriptase misincorporations in presence of m1A or to T7 aberrant activity leading promoter-less transcription events.[23,24,52] The second well-established site we investigated leveraging the same approach was the m1A falling on *MT-ND5* transcripts localized at chrM:13710(+). Again, basecalling features of the corresponding 5-6 nt-long intervals were slightly perturbed, in a tissue-concordant fashion, due to the estimated m1A deposition in ∼15-20% of the aligned reads (Fig. S7I-J). Strikingly, at sample-level resolution, we found that the m¹A-associated mismatch pattern was completely replaced in 5 of the 73 samples by high-quality single substitutions at flanking positions supported by both strands (blue boxes in Fig. S7I-J). For the sake of example, for two of these 5 samples, being a Stomach and a Brain - Spinal Cord, these outlier sites localized at −3 and −2 relative positions with respect to the chrM:13710 m1A site, respectively. Consistent with these observations, systematic germline variant calling (see Methods) independently validated and confirmed all candidate homoplasmic genomic variants (∼100% allele frequency) identified at these mitochondrial positions in both GTEx tissues.

**Figure 4.**
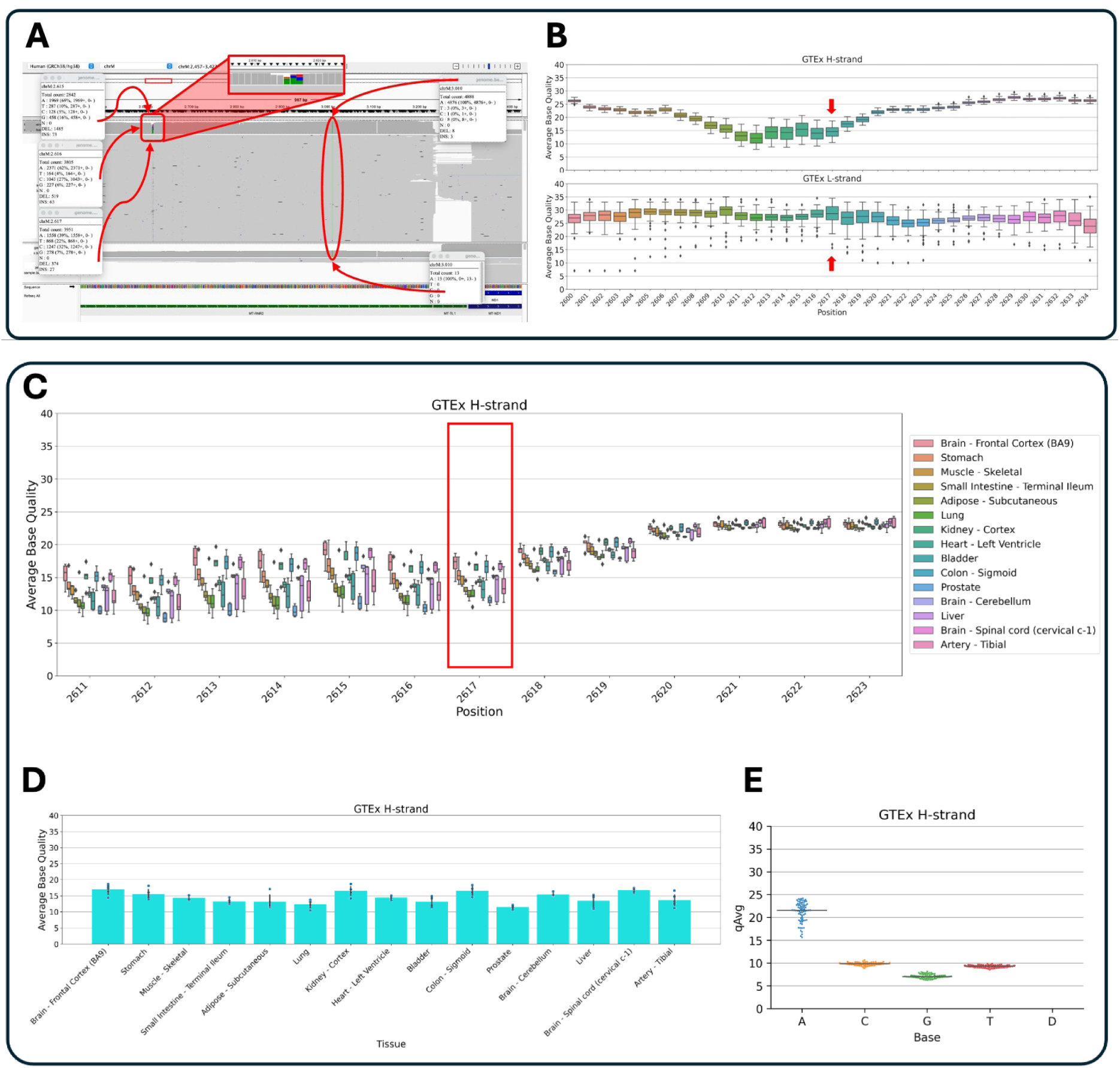
ONT data contain multiple layers of information exploitable to indirectly identify signatures of additional RNA modifications: the case of m1A in *MT-RNR2* transcripts. **(A)** An IGV snapshot showing the alignment profile of a representative kidney-cortex GTEx sample across the chrM:2457–3423 region, encompassing the *MT-RNR2* gene. A short interval surrounding the known m1A site at chrM:2617(+) displayed a strong, strand-specific increase in mismatched bases and deletions. Downstream of the m1A 2617 site, a homoplasmic variant with an approximately 100% substitution rate was observed and supported by both strands. **(B)** Average base-quality distributions across all analyzed samples within a ±17-nt window centered on the m1A chrM:2617 modified site (red arrows) showed a strand-specific shift toward lower quality scores on the H-strand, whereas the opposite L-strand had no evidence of comparable decrease, consistent with an effect associated with the presence of m1A. **(C–E)** Base-quality distributions on the H-strand stratified by tissue **(C)** and focused on the chrM:2617(+) position **(D)**. **(E)** The reduction in average basecalling quality (qAvg) at chrM:2617(+) was mainly due to low-confidence mismatched base calls, whereas reads carrying an A retained higher quality scores. This strongly suggested the m1A modification presence at this position (see Fig. S7 for additional details and other known m1A sites).

Notably, despite a higher frequency of estimated methylation in Brain - Spinal Cord than in Stomach samples, both variants appeared to have functional impact on m1A deposition, showing no basecalling feature alterations compared with companion tissue-matched biological replicates (Fig. S7K-L). As a consequence, we questioned them as causative cis-acting mutations disrupting required sequence context for TRMT10C-mediated decoration in *MT-ND5* transcripts. This is of pivotal importance since, at this position, m1As can fine-tune mitochondrial Complex I abundance and, consequently, the OXPHOS chain activity.[23,53] Intriguingly, the chrM:13708 position carrying a full G>A substitution (Fig. S7L) is classified as a known missense variant in OMIM (516005.0001), non-causative but statistically linked to Leber Optic Atrophy, an insight also confirmed by Safra et al. in 2017 using m^1^A-seq. The second G13707A variant found in a Stomach sample (Fig. S7K) is instead a predicted synonym polymorphism that we proposed here as a candidate, translationally silent, local, epitranscriptomics cis-regulatory determinant for m1A decoration of chrM:13710 in *MT-ND5*. Although further methodological developments are required for the precise direct and single-nucleotide identification leveraging ad-hoc algorithms,[26,54] these results suggest that ONT signals contain sufficient information to substantially expand the repertoire of detectable RNA modifications in human mitochondria.

### ONT single-molecule resolution is helpful in elucidating the timeline of mtRNA modification deposition during polycistronic transcript cleavage stages

We have established that ONT dRNA (RNA004) can be efficiently harnessed for deciphering the epitranscriptomic landscapes in mtRNAs of different biotypes and processing stages. Accordingly, we further challenged this technology by performing epitranscriptomic profiling during a bioinformatically simulated mtRNA processing pseudotime. To this extent, starting from the read classification shown in Fig. 1E, we redefined these classes by re-aggregating mitochondrial transcripts, aiming to prioritise progressively shorter read-lengths (see Material and Methods). Then, the same computational analysis performed for the global pool of reads (Fig. 3C-E) provided a draft of epitranscriptional maps at different simulated maturation stages (Table S3), from longer polycistronic precursors (≥ 5kb) to polyadenylated “fully-cleaved” mtRNA molecules (Fig. 5A-D). Despite the scarcity of reads longer than 5kb (Fig. S8), we identified a subset of long polycistronic precursors with a similar modification pattern to what was observed in global poly(A)+ reads (Fig. 3D, S6A-O), with Ψ again the top-ranked modification emerging in strongly clustered calls in mt-tRNA as well as antisense-mtRNAs. Moreover, weak signals in the two 16S rRNA Gm sites were detected at low stoichiometry (∼30%) and tissue occupancy (up to 4 tissues) in longer intermediates (Fig. 5A). Moving toward more mature stages (Fig. 5B-C), the modification landscape evolved closer to what was previously described (Fig. 3C-E) with more pronounced modification hallmarks. In virtually “fully-cleaved” transcripts (Fig. 5D), modifications on 16S rRNA were even stronger and diversified, with the two Gm reaching an average ∼80% modification frequency in all 15 tissues, with respect to overall Gm levels of ∼60% detected in the global poly(A)+ mixture (Fig. 3D, Table S1). To note, “fully-cleaved” transcripts showed increased pseudouridinylation levels in *MT-RNR2* at Ψ1397 (chrM:3067) from values of ∼26% in 9 of 15 tissues to ∼35% in 100% of samples and tissues. Additionally, these transcripts also carried emerging evidence of 16S Um1369 at position chrM:3039(+) with a weak occupancy frequency of ∼24% in 3 tissues. This is in line with previous knowledge[1] where Um1369 has been associated with quality control mechanisms and viewed as a licensing step during mitoribosome assembly. Furthermore, this suggested that by the means of our selection of “fully-cleaved” transcripts, we managed to enrich mt-rRNA final states occurring very late during the maturation timeline. Encouraged by these results and aware that classic dRNA sequencing is not able to efficiently capture real mature mt-rRNA, we sequenced one additional human lung sample in parallel using both the canonical poly(A)+ protocol and the native sequencing of in-vitro polyadenylated total RNAs of the same tissue (Fig. 5E-F, see Material and Methods). The latter represented a precious proxy to better elucidate the modification status of mt-rRNAs, as previously demonstrated by Fleming and Burrows in 2026.[49]

**Figure 5.**
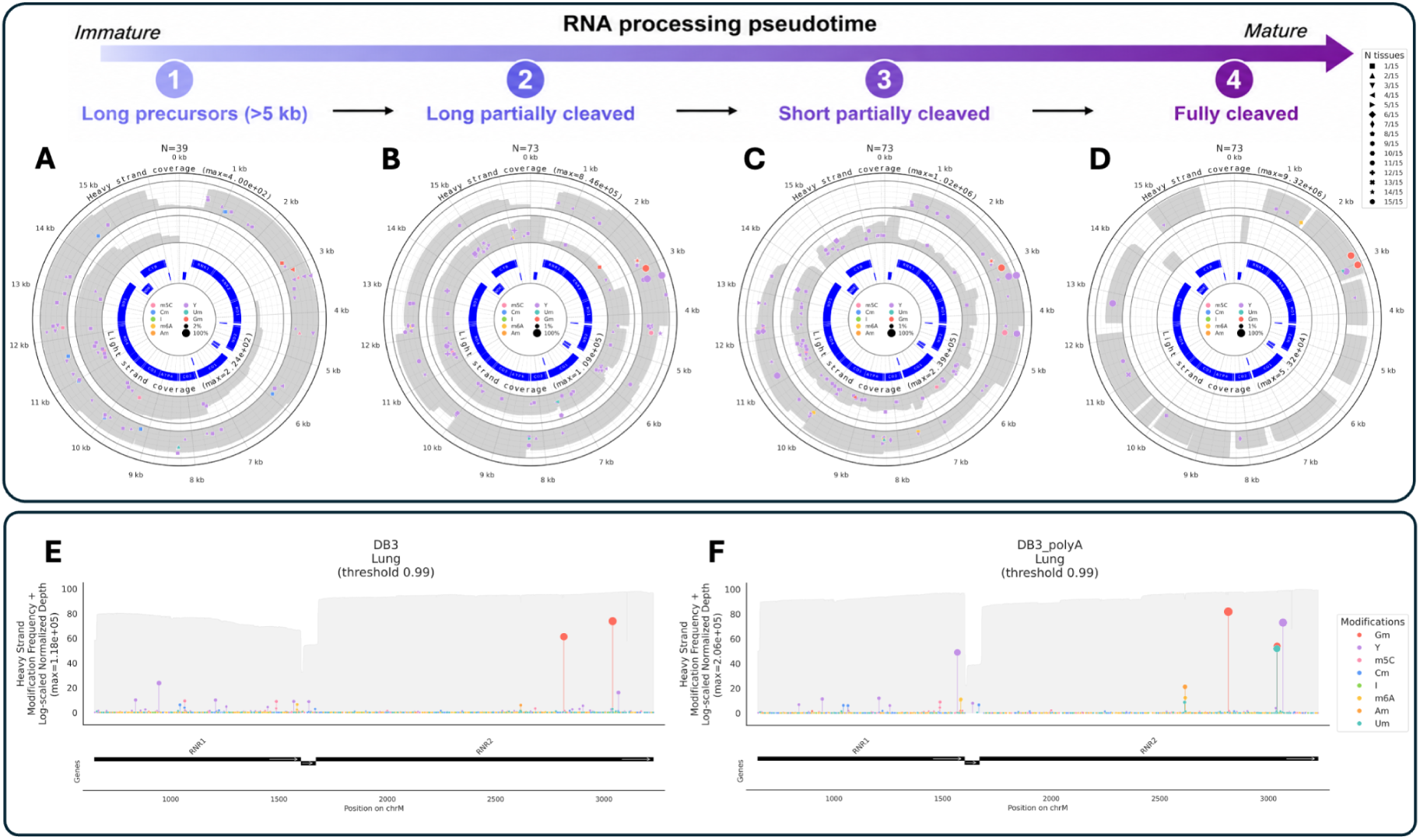
Single-molecule nature of the ONT-reads confirm epitranscriptomic modifications deposition as a nearly co-transcriptional process in parallel with the synthesis of long polycistronic mitochondrial RNAs. (A–D) Mitochondrial RNA modification profiles along an in-silico simulated processing pseudotime, progressing from immature long precursor transcripts to mature, fully cleaved RNAs. Reads were grouped into four processing states: **(A)** long precursors (>5 kb), **(B)** long partially cleaved transcripts, **(C)** short partially cleaved transcripts, and **(D)** fully cleaved transcripts. Circular plots show heavy- and light-strand summed, log-scaled and normalized (0-100) coverage across the whole mitochondrial genome along with candidate RNA modification sites detected. Colors indicate the predicted modification type (m5C, Cm, I, m6A, Am, pseudouridine [Y], Um, and Gm), while symbol shape and dimension indicate the number of tissues and the percentage of samples in which each site was detected, respectively. The number (N) of samples used during the analysis and represented in each processing class is indicated above each plot (not all samples had enough coverage for the longer class of transcripts). **(E–F)** Modification profiles across the mitochondrial rRNAs region encompassing *MT-RNR1* and *MT-RNR2* loci in a representative (independent, non-GTEx) lung sample, comparing **(E)** the classic dRNA and the **(F)** in-vitro poly-adenylated protocols (see Material and Methods section). Colored markers indicate candidate modification sites and their modification frequencies, whereas the grey background represents the log-scaled, normalized sum of depths. The full list of sites involved in modification calls across all the evaluated states are available at Table S3.

In our data, the in vitro polyadenylated dRNA sample showed several strong modification spikes on both 12S and 16S RNAs, now better represented from both numerical and maturation perspectives (Fig. 5E-F). Digging deeper, we noted a novel Ψ at chrM:1568(+) on 12S; this is interesting given recent discoveries about the relationship between 12S, PUS1, and pseudouridylation.[22,55] More explainable are the results found in in-vitro polyadenylated 16S transcripts where, along with two strong Gm signals, we detected high modification occupancy on chrM:3067(+) and chrM:3039(+) positions with 72.99% of Ψ and 51.90% of Um, respectively. As said, the latter is thought of as a final quality-control checkpoint for mitoribosome large-subunit maturation.[1]

## Discussion

Mitochondrial RNA modifications are increasingly recognized as important regulators of mt-tRNA folding, mitoribosome assembly and translational fidelity, with growing relevance for mitochondrial dysfunction in ageing- and disease-associated contexts.[1,4–7,23,25] However, the short-read approaches used so far provide only a fragmented, population-averaged view of these modifications and might inherit artefacts of short-read mitochondrial genomics, such as NUMTs misassignment.[56,57] By natively sequencing 73 post-mortem GTEx samples across 15 tissues with the RNA004 chemistry, our study provides, to our knowledge, the first single-molecule, tissue-resolved characterisation of the human mitochondrial epitranscriptome, directly linking individual modification events to transcript processing intermediates and polyadenylation status — an integration previously inaccessible to conventional techniques.

Using dRNA sequencing, we stratified polyadenylated mtRNAs into subgroups, from shorter, mature forms to longer immature processing intermediates (≥ 5kb). This in silico stratification revealed mt-tRNAs and mt-rRNAs as broadly modified while still embedded within polycistronic precursors. This confirmed that, on one hand, the population of polyadenylated transcripts captured by ONT dRNA is very heterogeneous and, on the other hand, it sustained the idea that mtRNA modifications deposition occur very early during cleavage of nascent mtRNA. Since many of the early modifications overlapped mt-tRNA regions, we hypothesize these as potentially helping in coordinating the cleavage and maturation of pre-mt-tRNA.[58–60] We cannot completely exclude that these modification events might simply randomly occur during polycistronic RNAs synthesis.

We also evaluated Dorado’s recently implemented poly(A)-tail length estimation algorithm across our large human tissues dataset. In our comparative analyses, Dorado-derived poly(A)-tail estimates recapitulated the expected differences between mt-mRNAs and mt-rRNAs in H-strand, supporting the reliability of the approach in mitochondrial transcripts.

One of the most important insights of our study is the solid set of filtering thresholds which strongly reduced false-positives and allowed the identification and curation of 85 high-confidence (Table S1; Table S3) sites involved in both stable and variable epitranscriptomic changes in polyadenylated mtRNAs. These sites alone explained the biological-variability across the 15 human tissues (Fig. 3E). Many of these sites were confirmed by a literature review covering the state-of-art of mtRNA modifications (Table S1) thus their targeted monitoring in patho-phisiological conditions might represent a valid starting point to capture the average epitranscriptional state of a given condition. We also observed a consistent enrichment of epitranscriptomic changes in L-strand-derived antisense-mtRNAs suggesting a role in mitochondrial transcript quality control and degradation. However, these modifications might also simply reflect off-target activity of writers enzymes whose primary substrates are other mtRNA biotypes. Said that, one limitation is that substoichiometric modifications calls can produce a variable amount of false-negatives and, also, few cases of cross-reactivity were identified and discussed in this study. The sensitivity of the used computational pipeline might be further refined in future specific use-cases.

Finally, the comparison between conventional and in-vitro polyadenylated ONT dRNA protocols highlighted how library preparation can substantially influence the fraction of the fetched mitochondrial transcriptome and epitranscriptome (Fig. 5E–F) and also well-sustained our computationally defined subset of “fully-cleaved” mt-rRNA transcripts. This experimental framework may be combined with diverse targeted enrichment approaches to interrogate specific mtRNA subpopulations, including underrepresented mitochondrial and leaked-cytosolic ds-mtRNAs.[6,11]

In conclusion, ONT dRNA sequencing enables the simultaneous investigation of mtRNA processing, epitranscriptomic modifications, and polyadenylation at single-molecule resolution, providing an integrated view of mitochondrial transcript biology that is inaccessible to conventional approaches. Our analyses revealed extensive tissue-specific variability across all these dimensions, uncovering a previously underappreciated layer of mitochondrial transcriptome regulation. Despite remaining challenges in the accurate identification of certain RNA modifications, our findings establish ONT sequencing as a powerful framework for dissecting the interplay between RNA maturation and epitranscriptomic regulation in physiological and disease contexts.

## Ethical Statement

In this study, residual RNA/tissue biospecimens from the Genotype-Tissue Expression (GTEx) Project biorepository — previously characterized by the GTEx Consortium using short-read RNA sequencing — were resequenced using long-read direct RNA sequencing (dRNAseq). Biospecimens were obtained under a Material Transfer Agreement (MTA) between University of Bari Aldo Moro, Italy and the GTEx biorepository, following approval of the corresponding Sample Availability/Access Request by the GTEx Access Committee (GTEx-AC).

## Acknowledgements

This study used material generated by the GTEx Project, supported by the Common Fund of the Office of the Director of the National Institutes of Health, and by NCI, NHGRI, NHLBI, NIDA, NIMH, and NINDS. We also thank Prof. Carmela Gissi of the University of Bari, Italy, for her valuable suggestions. Vincenzo Angiulli is a PhD student within the European School of Molecular Medicine (SEMM). The graphical abstract was created in https://BioRender.com.

## Author notes

Adriano Fonzino and Vincenzo Angiulli should be regarded as Joint First Authors.

## Data Availability

The datasets described in this study will be available through the database of Genotypes and Phenotypes (dbGaP) (https://dbgap.ncbi.nlm.nih.gov/). Data submission is underway and a study accession number will be available by the time of publication. Full metadata on the samples are already available in the GTEx project at accession number phs000424. All provided mitochondrial BAM files will also contain raw modification calls within MM / ML tags produced by Dorado basecaller.

## Code Availability

The used computer code developed for this bioinformatics analysis, consisting in several Python scripts and Jupyter-Notebooks, will be made available on GitHub at the following link: https://github.com/F0nz0/MitoNano.

## Declaration On the Usage of Generative AI and AI-Assisted Technologies

Generative AI/LLM tools were utilized to refine readability, correct grammatical mistakes, and to conduct some preliminary bibliographic checks. The authors remain completely responsible for the final scientific content.

## Materials and Methods

### Samples

Direct RNA sequencing was performed on 73 tissue samples from the Genotype-Tissue Expression (GTEx)^1^ project spanning 15 tissue types. Brain tissues included frontal cortex (BA9), cerebellum, and spinal cord (cervical c-1). Cardiovascular tissues consisted of the heart left ventricle and artery tibial. Digestive system samples encompassed liver, stomach, small intestine terminal ileum, and colon sigmoid. Excretory tissues included kidney cortex and bladder. Additional tissues were prostate (reproductive), lung (respiratory), skeletal muscle, and adipose tissue (subcutaneous). See Table S2 for more information. An additional commercially available Lung total RNA sample (“DB”) (Fig. 5E-F) was purchased from CellBio Scientific BioChain Institute Inc. (Catalog No.: R1234152-DC) (Fig.5E-F).

### RNA Quality Assessment, Library Construction, and Nanopore Sequencing

The integrity and purity of total RNA samples were verified via RIN scores and A260/280 absorbance ratios provided by the manufacturer. A purification step using RNA clean XP at a 1.8X ratio was performed to concentrate the samples and remove possible contaminants. The concentrations after clean-up were measured by Qubit fluorometer (Qubit RNA HS assay, Invitrogen). The “DB” total RNA sample was analyzed for fragment size and distribution using the Agilent Bioanalyzer, and concentration was quantified using the Qubit fluorometer (Qubit RNA HS assay, Invitrogen). The total available RNA input (ranging from approximately 300–1700 ng) was used for Nanopore library preparation with the Direct RNA Sequencing kit (SQK-RNA004), following the manufacturer’s protocol (Direct RNA Sequencing (SQK-RNA004), Version DRS_9195_v4_revI_30Jul2025). The resulting libraries were loaded onto a single FLO-PRO004RA PromethION Flow Cell (RNA) and sequenced on the PromethION 24 platform. For the “DB” sample an RNA input of 2600 ng was used for Nanopore library preparation with the Direct RNA sequencing (SQK-RNA004) kit, following the protocol “Direct RNA Sequencing (SQK-RNA004) Version: DRS_9195_v4_revI_30Jul2025”). The entire library yield, corresponding to 176 ng, was loaded onto a single FLO-PRO004RA PromethION Flow Cell (RNA) and sequenced on PromethION 24 device.

### In-vitro polyadenylation

An input of 3,9 µg of the “DB” RNA sample was polyadenylated following the protocol “3′ Polyadenylation of RNA Transcripts Using E. coli Poly(A) Polymerase (PAP)”. The polyadenylation reaction was performed by incubating the sample at 37 °C for 5 min, followed by a clean up using RNase-free SPRI beads 1.8X. 500 ng of the resulting poly-A RNA was used for Nanopore library preparation with the Direct RNA sequencing (SQK-RNA004) kit, following the protocol “Direct RNA Sequencing (SQK-RNA004) Version: DRS_9195_v4_revI_30Jul2025”). The entire library yield, corresponding to 87 ng, was loaded onto a single FLO-PRO004RA PromethION Flow Cell (RNA) and sequenced on PromethION 24 device.

### Cell Line Validation Data

To validate epitranscriptomic findings, we utilized publicly available direct RNA sequencing data from two cell line samples for independent verification: HEK293T (human embryonic kidney 293T cells) and HeLa (human cervical carcinoma cells), each profiled in both native RNA and in vitro transcribed (IVT) RNA formats^2^. These datasets, obtained from the ENA BioProject PRJEB80229, served as external validation controls. IVT samples were used as negative controls to distinguish biological modifications from sequencing artefacts.

### Basecalling and QC

Raw nanopore reads in POD5 format were re-basecalled using Dorado v5.3.0 with the rna004_130bps_sup@v5.3.0 model, which simultaneously detects eight nucleotide modifications: 5-methylcytosine (m5C), 2’-O-methylcytosine (2OmeC), inosine (I), N6-methyladenosine (m6A), 2’-O-methyladenosine (2OmeA), pseudouridine (Y), 2’-O-methyluridine (2OmeU), and 2’-O-methylguanosine (2OmeG). Basecalling was performed with a minimum average quality score threshold of Q ≥ 10, employing the flags --estimate-poly-a, --emit-moves, and --emit-summary. GPU acceleration was applied, and output files comprised modified BAM (modBAM) with embedded modification probabilities. Quality metrics of basecalled reads were assessed using NanoPlot^3^, including read length distribution (N50, mean, median), quality score distribution and statistics, and pass/fail statistics for reads passing Q ≥ 10.

### Mapping and Filtering

Basecalled reads were aligned to the human GRCh38 genome assembly using Dorado aligner (v5.3.0) with the -x splice preset optimized for spliced reads, producing coordinate-sorted BAM output. Only primary mapped reads to the mitochondrial reference genome were retained for downstream analysis into separate BAM files for heavy and light strands. Summary statistics for mitochondrial reads are provided in Table S2.

### Classification of mitochondrial-reads

Read-level information for all primary mitochondrial alignments was extracted using Pysam^4^ (v0.23.3). A strict filter was applied to explicitly exclude any reads containing splice junctions, which were identified by the presence of ‘N’ operations in their CIGAR string. The retained non-spliced reads were then systematically classified into functionally relevant categories based on their extent of overlap with annotated mitochondrial genes from GENCODE v49, supplemented with a custom annotation track for the 7S RNA on the light strand (positions 190–407). This assignment was based on the number of overlapping genes, the percentage of gene overlap, and base-pair support (e.g., minimum 30 bp and 30% overlap for precursor/multi-gene support), resulting in four functional classes: *Complete gene:* reads overlapping a single gene by ≥ 90% or reads spanning multiple genes but lacking sufficient support to be classified as “precursor | multi-gene”. *Partial gene:* reads overlapping only a single gene by < 90% (includes 50–90% partial overlap and < 50% low support overlap). *Precursor | Multi-gene:* reads spanning multiple genes, with at least one gene overlap satisfying minimum support thresholds (≥ 30 bp and ≥ 30% coverage). *Non Genic Region (NGR):* reads mapping entirely outside of annotated gene features. This classification can enable functional investigation of modification patterns across different transcript structures and biogenesis pathways by using additional filtering.

### In silico simulation of mtRNA processing pseudo-time

Starting from the classification of reads, a further polishing and grouping of the classes was performed aiming at in silico simulating the mtRNA processing pseudo-time from longer poly(A)-tailed precursor to more mature shorter forms, this guided by the gene-annotation (Fig. 5A-D). First of all, only mitochondrial primary mapped reads with a mapping quality score higher than 30 and 20, for H- and L-strand, were retained for subsequent steps, respectively. While longer reads with a length>5kb were simply retrieved based on their length since their low abundance (∼1k reads) and re-classified as “Long precursor (> 5kb)” class, for the other new classes two different strategies were used based on the strand, this across the simulated pseudotime. Thus, for H-strand-derived reads, the new “Fully cleaved” class was re-assigned to all reads previously classified as “complete-gene”, with a single overlapping gene and with start-stop coordinates falling within the corresponding gene-annotation track. Bicistronic mtRNAs for both *MT-ATP8*, *MT-ATP6* and *MT-ND4L*, *MT-ND4* were retrieved and re-assigned to “Fully cleaved” class from the “precursor_gene” class (obtained with the first classification), focusing on reads covering at least the 90% of the bicistronic intervals and ensuring start-stop coordinates fell within corresponding genomic boundaries. All the remaining reads resulted excluding the re-assigned “Fully cleaved” ones were used in for last two grouping, using few further required conditions: 1) previously classified as “precursor-gene”; 2) with at least 3 covered gene-tracks; 3) with a reference length >= 150-nt; 4) containing at least one mt-tRNA feature. This big group was then again split into “Long” and “Short Partially Cleaved” classes based on their reference-length using as a discriminative value the median of their length distribution. For the L-strand re-classification, only reverse-mapping reads previously classified as “complete-gene” and covering precisely only a single-track with start-stop coordinates within the feature-boundaries, were classified as “Fully Cleaved”. All other L-strand-derived reads longer than 150-nt and not previously classified as “partial-gene” were divided into “Long” and “Short Partially Cleaved” again using the 50th percentile and split point. The 4 reads-lists were used to create for each sample, filtered mini-BAMs files containing re-grouped reads by the usage of samtools view -N flag. These files were then indexed and both modification calling and depth profiling was performed as carried out on the global mixture of reads.

### Detection of Epitranscriptomic Modifications and Selection of High-confidence sites

Modification probabilities and frequencies were extracted from basecalled modBAM files using modkit pileup (version 0.6.1) with bedRMod format output, which summarize per-position, per-strand, and per-modification-type probability scores. The analysis was performed with strand-aware pileups for forward and reverse strands. During this step, a strict base-level statistical filter was applied using the --filter-threshold 0.99 parameter. This filter defines the minimum probability for a modification call on a single nucleotide to be considered valid for counting purposes. Specifically, only reads with a modification probability > 0.99 at a given site are included in the modified count for that position. To generate a final set of robust, biologically relevant modification sites, additional empirical filters were applied. The filtering process evaluated all detected modification occurrences against strict thresholds based on the metrics provided by the modkit bedRmod output format. Specifically, we required a minimum valid coverage (score), which represents the number of reads with confident basecalls passing the probability filters (Nvalid_cov), of at least 10. We also mandated a minimum total read depth (coverage), defined in the bedRmod format as the sum of valid and failed calls at a given position (Nvalid_cov + Nfail), of at least 10 reads. To ensure high-quality data at the site, the ratio of the valid coverage to total coverage (score/coverage) had to be ≥ 0.4, meaning at least 40% of the evaluated reads yielded a confident modification or canonical call. Furthermore, we filtered for a modification frequency or stoichiometry of ≥ 20%, alongside a requirement for at least 3 distinct reads supporting the modification. Satisfying all these criteria simultaneously ensures the selection of modifications that are strongly detected, technically reproducible, and not rare outliers. This yielded 1,499 high-confidence modification occurrences across all GTEx samples, which were used to summarize the global distribution of modification classes, strands, and gene types (Fig. 1C). By grouping these occurrences by genomic position and modification type, a set of 85 unique bona fide modified sites was defined (Fig. 1D). Two additional missing-data filters were then applied in sequence based on missingness percentiles. First, samples with a count of missing modification calls at or above the 98th percentile were removed, reducing the cohort from 73 to 71 samples. Second, modification sites exhibiting missingness across the remaining samples greater than the 76th percentile were excluded, leaving 68 high-confidence sites that were consistently observed across the 71 retained samples. Any remaining missing values in this filtered matrix were then imputed using the mean modification frequency for each respective site. The final matrix was used for downstream hierarchical clustering performed using the Seaborn^5^ Python library and its high-level function clustermap, which makes, in turn, internal use of the SciPy^6^ scientific library (Fig. 1E).

Due to the current lack of Dorado pre-trained models for m1A detection in RNA004 sequencing data, the Python module pysam^4^ (v0.18.0) was exploited to retrieve base-quality and counts information from filtered aligned mitochondrial reads, randomly down-sampling to a maximum of ∼500 reads per genomic position. Specifically, for each covered reference position, the corresponding pileup column was examined, and the average base quality and the mismatch/error rate were calculated separately for each of the four canonical nucleotides (and deletions), when present. Additionally, an overall and per-position average base quality was then computed and used as a proxy for m1A presence across all GTEx samples on both mitochondrial strands (Fig. 4 and S7). To validate this approach, direct RNA sequencing datasets from human cell lines (HEK and HeLa; see the Cell Line Validation Data section above) were downloaded along with their corresponding IVT negative controls. Because IVT controls are expected to be devoid of m1A modifications, they should not exhibit the putative reduction in base quality associated with m1A-containing native transcripts. On the contrary, m1A sites have previously been reported to generate high-confidence mismatches due to reverse-transcription-induced misincorporation events^7,8^. Therefore, positions showing reduced base quality in native samples, but not in the corresponding IVT controls and displaying strong single-position mismatches in IVT, were considered consistent with the presence of m1A.

For all the modification calls falling within a mt-tRNA annotation, genomic coordinates were converted to the corresponding tRNA-relative positions using mvTool9 v.7.1, which leverages the HmtDB Patho-Table^9-11^, so enabling a comparison with previously published studies.

### Variant calling

To rule out the possibility that basecalling-feature perturbations attributed to m1A deposition were instead driven by underlying genomic variation, we performed germline variant calling on all direct RNA-seq datasets, including GTEx tissue samples (n=73) and the human cell-line dRNA and matched IVT controls from Zou et al.^2^ Variant calling was carried out with Clair3-RNA (v0.2.2, https://github.com/HKU-BAL/Clair3-RNA)^12^ on genome-aligned BAM files, using the ont_dorado_drna004 platform model and GRCh38 (primary assembly) as reference. Calling was performed genome-wide (--include_all_ctgs), with default quality and coverage thresholds (minimum base quality 8, SNP minimum allele frequency 0.08, indel minimum allele frequency 0.15, minimum coverage 4×). Candidate variants were further annotated against the REDIportal database (--tag_variant_using_readiportal). Only variants supported by a quality score (QUAL) ≥12 were retained as high-confidence homoplasmic candidates for downstream interpretation.

Resulting VCF files were manually inspected at the mitochondrial positions of interest to assess strand support, allele frequency (homoplasmy), and read depth, and to cross-validate candidate cis-acting variants identified through basecalling-feature analysis.

### Statistical Analysis

The non-parametric Wilcoxon-Mann-Whitney (Mann-Whitney U-test) for independent samples was used for the computation of statistical significance when comparing different distributions of values and considered valid with p-values <= 0.01. We used the stats module of the SciPy^6^ Python scientific library as a computational implementation of this test. Pearson’s correlation coefficient was computed using the same Python library and module and using the pearsonr function. For further detail regarding the threshold selection during modification calling using Modkit please refer to the previous Method section.

---

**Supplementary Figure 1.**
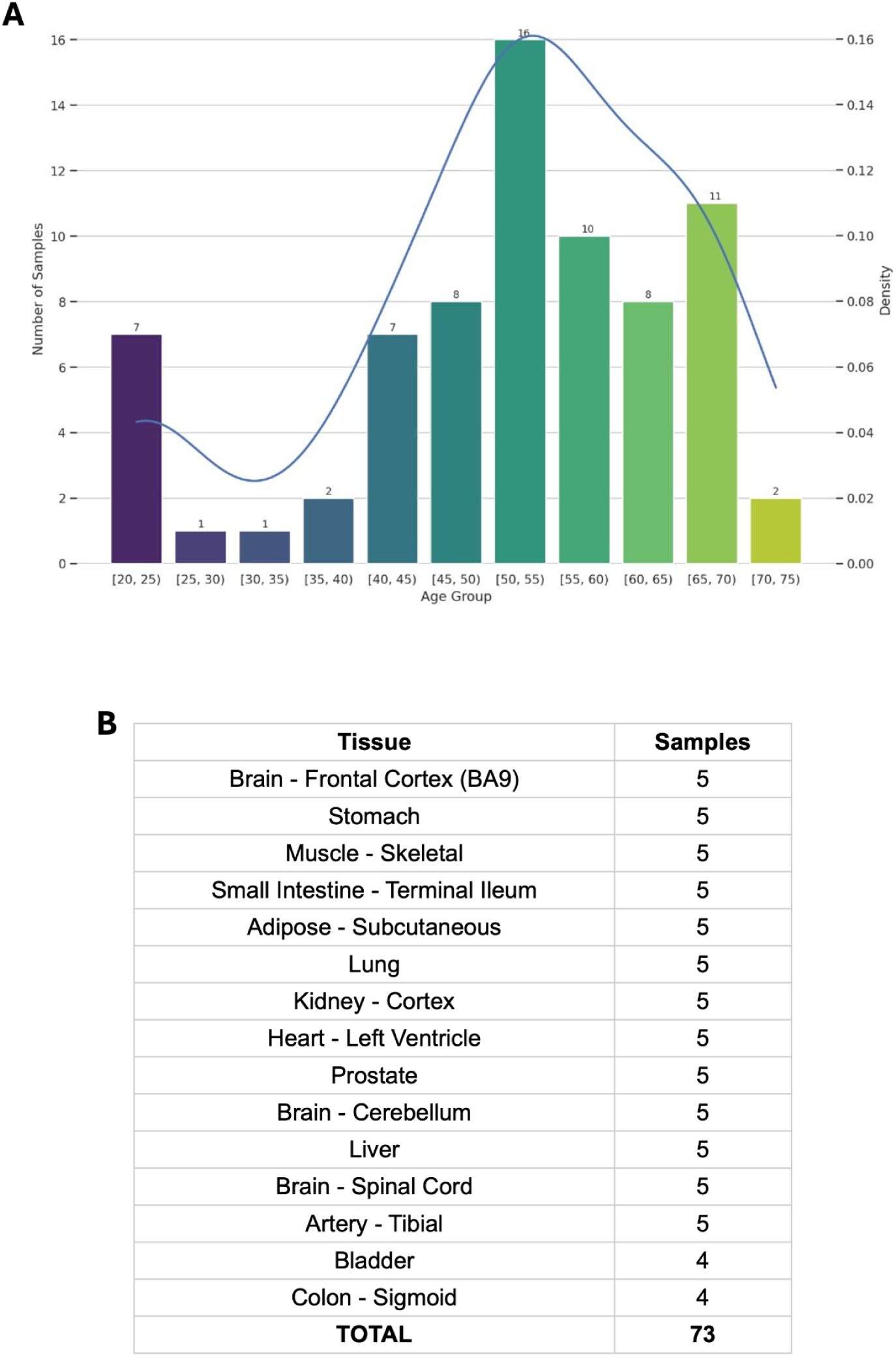
Dataset description. Age **(A)** and tissue **(B)** distributions for all the 73 GTEx analysed samples.

**Supplementary Figure 2.**
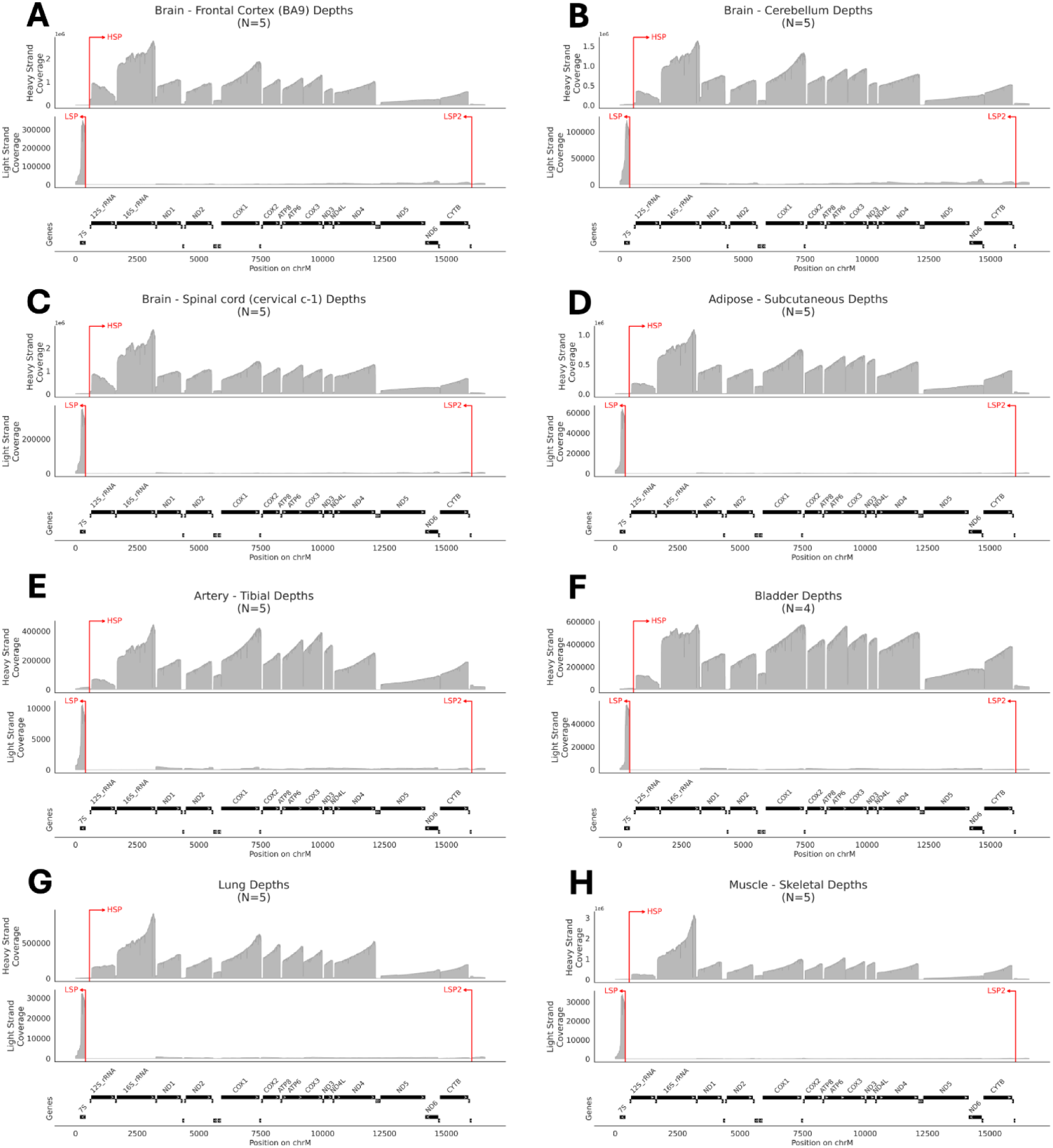
Coverage profiles across all the 73 samples - first batch of tissues. (A-H) Forward (upper panels) and reverse (lower panels) depths of coverage were aggregated for every genomic position summing the depths of all the samples from the same tissue. In red are depicted Heavy-strand (HSP), Light-strand (LSP) and Light-strand 2 (LSP2) Promoters. The number (N) of samples is indicated below each tissue name in brackets.

**Supplementary Figure 3.**
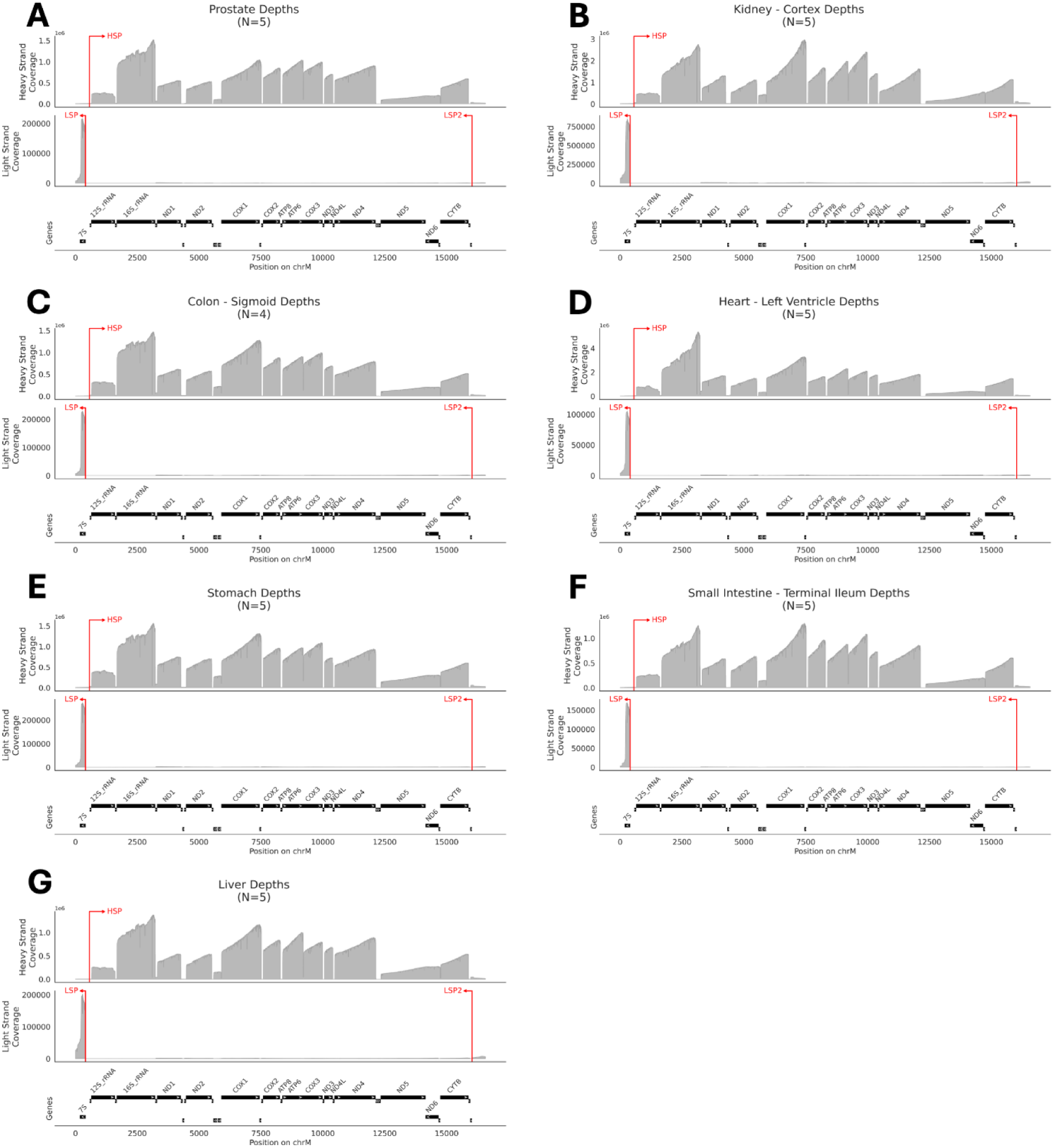
Coverage profiles across all the 73 samples - second batch of tissues. (A-G) Forward (upper panels) and reverse (lower panels) depths of coverage were aggregated for every genomic position summing the depths of all the samples of the same tissue. In red are depicted Heavy-strand (HSP), Light-strand (LSP) and Light-strand 2 (LSP2) Promoters. The number (N) of samples is indicated below each tissue name in brackets.

**Supplementary Figure 4.**
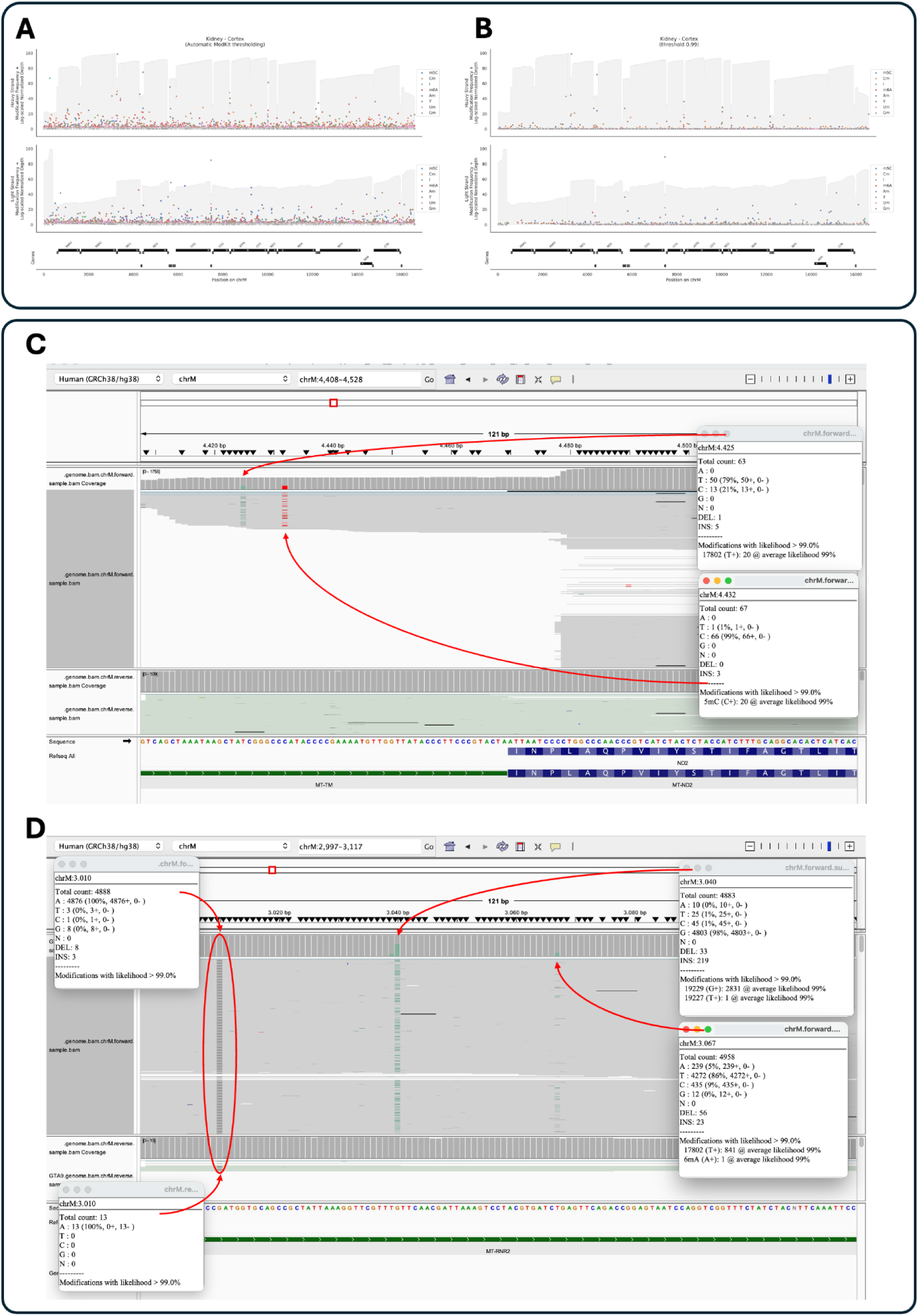
Detection of epitranscriptomic modifications on poly(A)+ transcripts by ONT. (A-B) Mitochondrial RNA modification profiles for an example kidney-cortex sample. Modification frequencies are shown across the mitochondrial genome for the heavy (top) and light (bottom) strands, together with the corresponding log-scaled normalized sequencing depth (gray background tracks). Detected modified positions are colored according to the modification class. The two plots are intended to compare the effect of using either the modkit standard automatic modification thresholding **(A)** or a higher stringency by setting a custom modification threshold to 0.99 **(B)** which can be useful in heavily modified mitochondrial regions. On the bottom of each plot are reported enriched GENCODE annotations as black boxes, where the white rows indicate features orientation (for further details about modification codes/symbols refer to main text Fig.3 caption). **(C-D)** IGV screens of subsampled mitochondrial reads of **(C)** chrM:4408-4528 and **(D)** chrM:2997-3117 regions encompassing the *MT-TM*/*MT-ND2* and *MT-RNR2* loci, respectively. (Modification codes conversion for IGV popup windows: 17802 → Pseudouridine; 5mC → 5-Methylcytosine; 19229 → 2’-O-methylguanosine; 19227 → 2’-O-methyluridine; 6mA → N(6)-Methyladenosine). **(C)** Transcripts containing MT-TM feature were successfully captured and sequenced during classic ONT dRNA protocols and appeared decorated by two known modifications at the positions 4425 and 4432 carrying Ψ and m5C, respectively. To note, the m5C could be interpreted as an intermediate state prior to the f5C maturation in MT-tRNAs. **(D)** As expected, *MT-RNR2* transcripts showed a very high level of 2’-O-methylguanosine on chrM:3040(+) while L-strand transcripts were not involved, in this region, by any modification signals. To note, the upstream chrM:3010 coordinate carried an homoplasmic variant with strand-accordance.

**Supplementary Figure 5.**
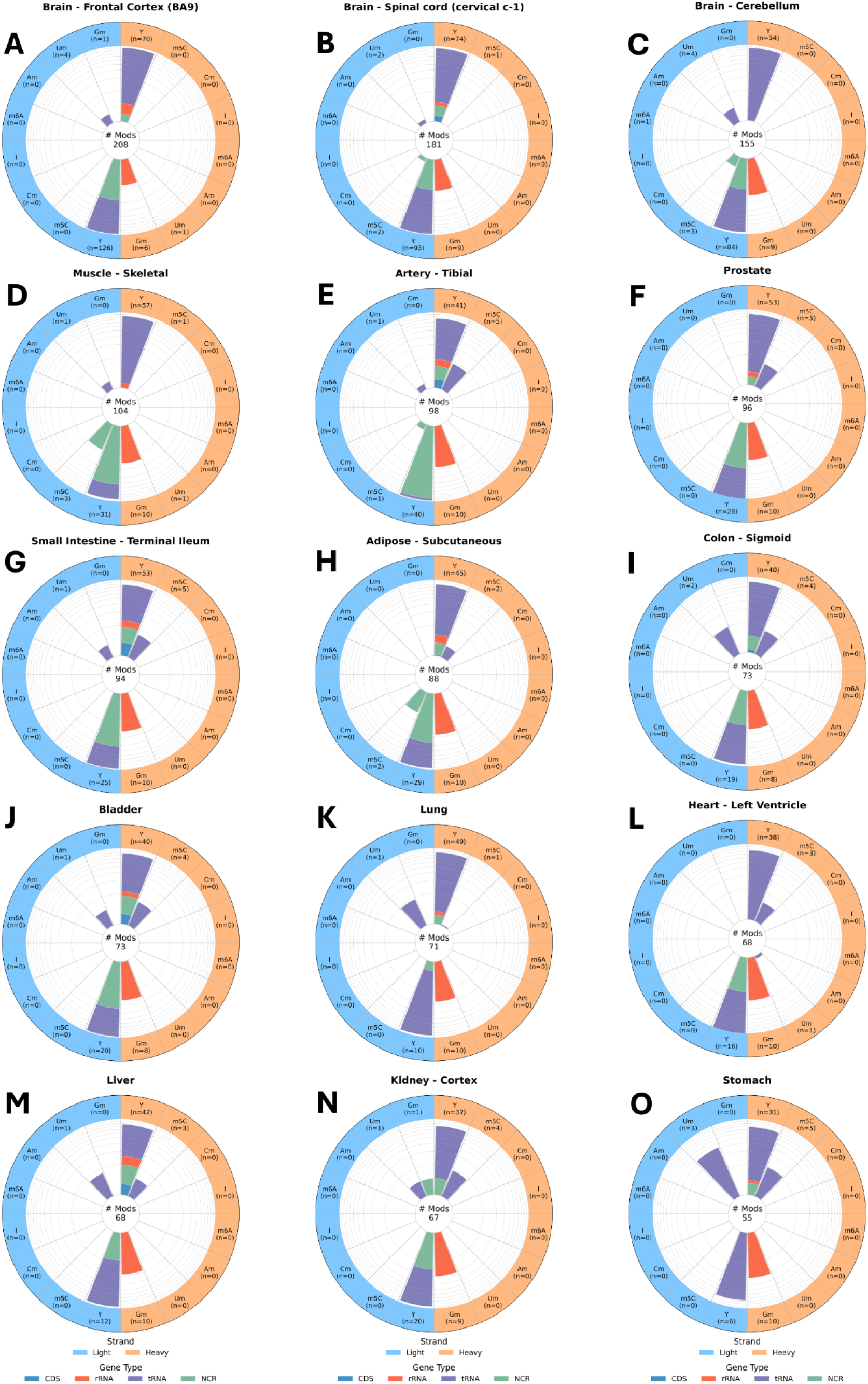
(A-O) Counts, stratified per strand of modification type across all GTEx samples, with indication of the genomic regions involved. Bar height indicates intra-strand site abundance on a logarithmic scale. Each plot summarizes detected modification counts of the corresponding tissue.

**Supplementary Figure 6.**
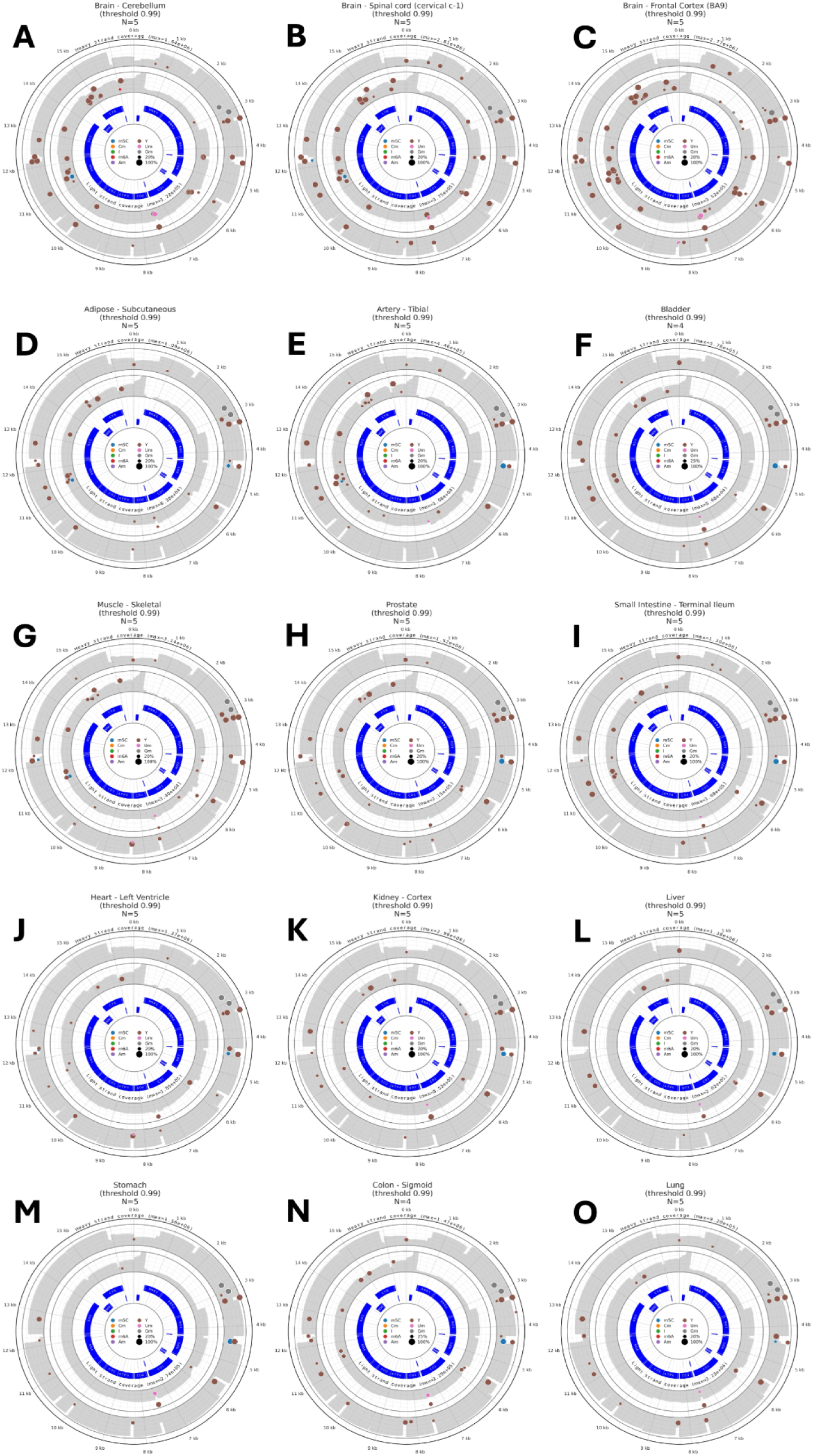
Epitranscriptomic modification detection in 15 human tissues. (A-O) Here depicted, for each analyzed tissue, a circular plot showing both H- (outer loop) and L-strand (inner loop) log-scaled and normalized (0-100) coverage across the mitochondrial genome, along with detected candidate RNA modification calls. A color scheme indicates modification types (m5C, Cm, I, m6A, Am, pseudouridylation [Ψ], Um, and Gm). Symbol dimension represents the number of samples, in percentage, for each modified site. N stands for the total number of samples used during the analysis for each tissue (reported within plot titles).

**Supplementary Figure 7.**
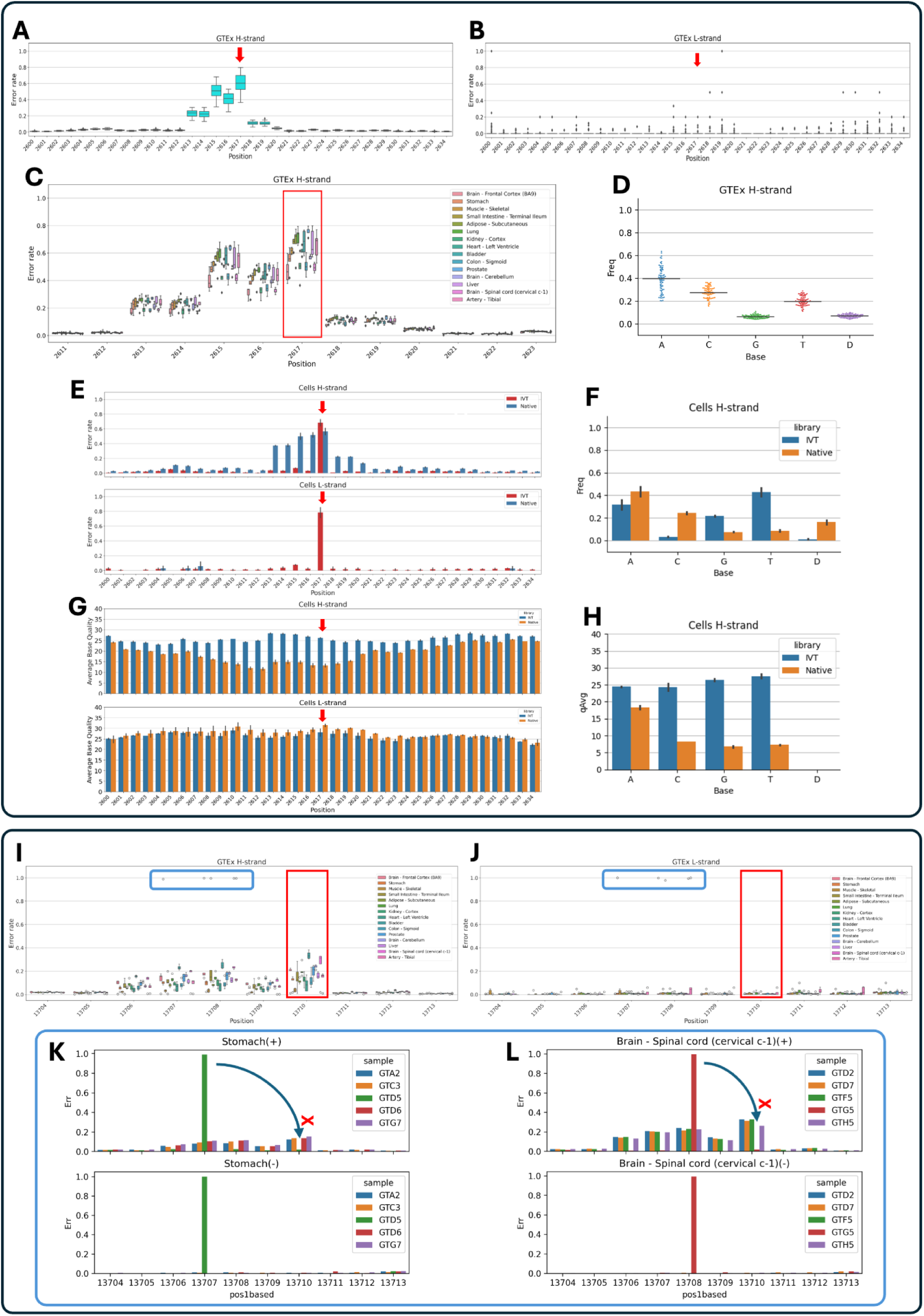
Basecalling features can be harnessed to estimate m1A presence and levels at known sites as well as to evaluate effects of flanking genomic variations and sequence contexts. (A–D) Analysis of the known m¹A site at chrM:2617(+) within *MT-RNR2* in GTEx samples. (A–B) Position-wise error rates across a ± 17 nt-long window surrounding chrM:2617 on the (A) H- and (B) L-strands, respectively. The known m¹A position is indicated by red arrows and is characterized by a clear increase in H-strand related mismatched bases. (C) H-strand error-rate profiles stratified by tissue, highlighting the reproducibility and the tissue-specific variability of the local error signature surrounding chrM:2617(+). In (D) the distribution of bases at chrM:2617(+) across all GTEx samples, showing the frequencies of reference and alternative nucleotide calls along with unexpected deletions. (E–H) Comparison of native and in vitro-transcribed (IVT) direct RNA sequencing data from human cell-lines (dRNA N=2, IVT-dRNA N=2), with IVT RNAs used as unmodified internal negative control. (E) Position-wise error profiles for native (blue) and IVT (red) reads around the chrM:2617 query site. (F) Bar plot depicting base-call composition at chrM:2617 in native (orange) and IVT (blue) H-strand reads. (G) Average basecalling quality across the same chrM:2600-2634 interval for native and IVT reads on both strands of two human cell-lines. (H) Base-specific average quality scores (qAvg) at chrM:2617(+), revealed a marked reduction in basecalling quality for non-reference calls in native RNA with respect to the IVT control mismatched bases. (I–L) Analysis of the second known mitochondrial m¹A site at chrM:13710(+) within the *MT-ND5* gene. (I–J) Mismatch/Error-rate profiles across the chrM:13710 surrounding region in all GTEx samples for (I) H- and (J) L-strands, respectively. The red boxes highlight the known *MT-ND5* m¹A site, whereas the blue boxes indicate nearby positions displaying near-complete mismatches in individual samples, on both strands. (K–L) Representative sample-level profiles from Stomach and Brain - Spinal Cord tissues illustrate the distinction between strand-symmetric, near-complete mismatches at neighboring positions and the partial, H-strand-specific error signature at chrM:13710(+), consistent with an RNA-level modification (m1A) rather than a genomic substitution. To note, samples with homoplasmic variant at both chrM:13707 and chrM:13708 showed an error rate on chrM:13710(+) genomic coordinate close to 0 with respect to all other samples from the same tissue, suggesting a causative role in disrupting m1A deposition and a strong interplay between surrounding sequence contexts and this methylation.

**Supplementary Figure 8.**
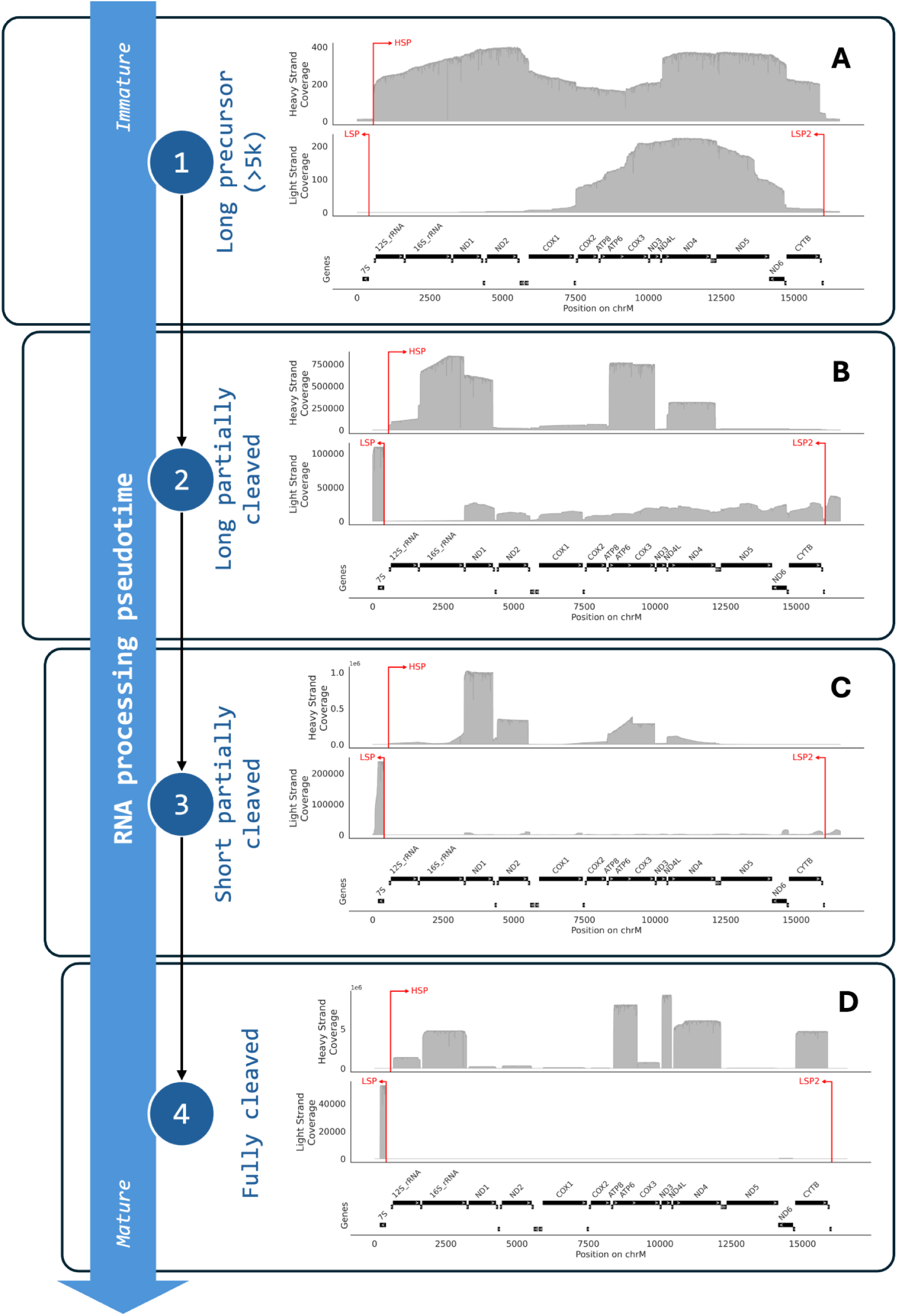
Bioinformatic simulation of mitochondrial polycistronic RNAs processing pseudotime using dRNA ONT reads. (A-D) The classification of mitochondrial reads allowed a further finest stratification of mitochondrial mapped reads based on both the read-length and the number and the percentage of covered genes/features. The reads were grouped from the longest and more immature (A - stage 1) to the putatively more matured and cleaved (D - stage 4) ones. Gray tracks show sum of sequencing depths in all the analyzed samples for each given classification group (<=73, for the actual number see main text Fig. 5) while red arrows represent transcription promoters sites (HSP: Heavy-Strand Promoter; LSP: Light-Strand Promoter; LSP2: Light-Strand Promoter 2). Black tracks on the bottom of each plot depict the main underlying GENCODE annotations (with the additional 7S RNA track) where their orientation/end position is encoded by white arrows inside boxes.

## Supplementary Data

**Table S1.** List of detected and curated sites involved in RNA modifications deposition in GTEx samples. The table contains genomic coordinates of sites passing multiple filtering procedures and involved in an epitranscriptomic modification event in at least one sample-tissue. Also, additional information is reported, for every site, about depth, modification type, gene(s), Biotype(s) (empty for sites not overlapping any known GENECODE gene/track/annotation), Gene/Region, Linear Position relative to GENCODE V49 annotation, position in tRNA (for modifications falling in tRNA tracks, see Material and Methods for further details), prior knowledge of modifications along with relevant bibliographic sources and biological-technical interpretation. Additionally, the last columns report quantitative metrics of sites passing filtering being these 1) the average modification frequency and 2) the number of both samples and tissues involved in a given modification call. Modification codes: Y (Ψ) → pseudouridine; Gm → 2’-O-methylguanosine; Um → 2’-O-methyluridine; m5C → 5-methylcytosine; m6A → N⁶-methyladenosine. (+): Heavy-strand; (-): Light-strand. “Depth_sum” stands for the sum of all the depths of coverage in all the analyzed samples for each coordinate/site.

| **Tissue** | **samples** | **reads** | **mean** | **std** | **min** | **25%** | **median** | **75%** | **max** |
|---|---|---|---|---|---|---|---|---|---|
| Colon - Sigmoid | 4 | 11,243,468 | 816.9 | 509.6 | 80 | 360 | 757 | 1088 | 8,063 |
| Prostate | 5 | 11,082,655 | 800.4 | 498.6 | 80 | 351 | 749 | 1053 | 6,911 |
| Bladder | 4 | 6,159,119 | 804.2 | 497.4 | 80 | 360 | 745 | 1050 | 7,468 |
| Liver | 5 | 10,880,478 | 799.3 | 500.7 | 80 | 358 | 734 | 1048 | 6,884 |
| Stomach | 5 | 12,859,408 | 793.7 | 507.6 | 80 | 352 | 730 | 1039 | 7,856 |
| Adipose - Subcutaneous | 5 | 7,863,957 | 758.7 | 481.9 | 80 | 346 | 722 | 1019 | 9,851 |
| Small Intestine - Terminal Ileum | 5 | 11,023,149 | 747.8 | 478.3 | 80 | 344 | 718 | 985 | 6,302 |
| Heart - Left Ventricle | 5 | 29,285,887 | 759.7 | 492.3 | 80 | 344 | 717 | 1032 | 8,065 |
| Brain - Cerebellum | 5 | 11,962,577 | 762.2 | 509.8 | 80 | 342 | 715 | 1028 | 8,731 |
| Artery - Tibial | 5 | 3,870,269 | 721.8 | 478.2 | 80 | 340 | 683 | 954 | 5,051 |
| Kidney - Cortex | 5 | 23,894,246 | 703.3 | 467.3 | 80 | 334 | 648 | 944 | 8,091 |
| Lung | 5 | 5,844,353 | 700.1 | 480.9 | 80 | 312 | 632 | 949 | 5,963 |
| Brain - Frontal Cortex (BA9) | 5 | 19,255,386 | 681.2 | 490.1 | 80 | 289 | 574 | 938 | 9,390 |
| Muscle - Skeletal | 5 | 13,430,593 | 665.6 | 466.9 | 80 | 299 | 551 | 916 | 7,798 |
| Brain - Spinal cord (cervical c-1) | 5 | 20,635,171 | 636.8 | 465.4 | 80 | 269 | 501 | 852 | 9,458 |

**Table S2 | Summary statistics of mitochondrial reads.** Counts and length distributions of mapped reads on mitochondrial reference genome.

**Table S3 | List of detected sites involved in epitranscriptomics changes in GTEx samples across different in silico simulated RNA processing states.** The table contains genomic coordinates of sites passing multiple filtering procedures and involved in epitranscriptomic events in at least one sample-tissue. Each site reports information of summed sequencing depth, modification type, gene(s), Region(s) (empty for sites not overlapping any annotation), average modification frequency, sample and tissue counts and the corresponding processing group. Modification codes: Y (Ψ) → pseudouridine; Gm → 2’-O-methylguanosine; Um → 2’-O-methyluridine; m5C → 5-methylcytosine; m6A → N⁶-methyladenosine. (+): Heavy-strand; (-): Light-strand. “Depth_sum” stands for the sum of all the depths of coverage in all the analyzed samples for each coordinate/site.

